# Carbon catabolite repression renders *Staphylococcus aureus* dependent on high-affinity proline transport for intracellular growth in macrophages

**DOI:** 10.64898/2026.11.27.769767

**Authors:** Sajal Ghai, Ronald S. Flannagan, David E. Heinrichs

## Abstract

*Staphylococcus aureus* is a major global pathogen that causes a wide range of infections, owing in part to its ability to evade host immunity. Macrophages are key immune cells that clear bacteria through phagocytosis and phagolysosome formation. *S. aureus,* however, resists phagolysosomal killing and proliferates intracellularly. Replication in this niche requires that *S. aureus* acquire nutrients, including amino acids such as proline, from the macrophage. Here, we show that *S. aureus* lacking both primary proline transporters, PutP and ProT (Δ2), grows poorly in murine and primary human macrophages. Exogenously provided proline rescued the growth of the Δ2 strain *in vitro* and within macrophages, demonstrating that this growth defect is proline dependent. Defective growth of the Δ2 strain was also rescued by inactivation of *ccpA* (Δ3), suggesting that the phagosome contains sufficient glycolytic flux to repress proline biosynthesis in *S. aureus.* To verify that de-repression of proline biosynthesis rescued growth of the Δ2 strain within macrophages, the *proC* gene was inactivated, giving rise to a strain called Δ4. Relative to the Δ3 mutant, this mutant grew poorly in murine and human macrophages, establishing that proline synthesis underlies the improved intracellular growth of the Δ3 strain and that *S. aureus* experiences carbon catabolite repression (CCR) within macrophages. To test this directly, we fused the CcpA-regulated promoter of *rocD* to GFP, creating a CcpA-responsive reporter plasmid. In macrophages, GFP expression was repressed in wild-type *S. aureus* but not in a *ccpA* mutant, confirming that the *S. aureus*-containing phagosome contains sufficient glycolytic flux to impose CcpA-dependent transcriptional repression on the bacteria. Taken together, these data reveal that *S. aureus* requires high-affinity proline transport to grow within macrophages and that the nutrient requirements of *S. aureus* are shaped by glycolytic substrates available in this niche.

**Author summary:** *Staphylococcus aureus* is a bacterium that causes infections ranging from minor skin conditions to life-threatening pneumonia and endocarditis. Macrophages are immune cells that engulf invading bacteria and attempt to destroy them inside an acidic compartment called the phagosome. *S. aureus*, however, can withstand this attack and even multiply inside macrophages, helping the bacteria spread through the body. To grow in this confined space, the bacteria must acquire nutrients, including amino acids such as proline, that are scarce there. Here we show that *S. aureus* depends on two high-affinity proline transporters to grow inside mouse and primary human macrophages: bacteria lacking both grow poorly, and supplying extra proline restores their growth. We further found that the phagosome holds enough glycolytic substrates to switch off proline biosynthesis through a process known as carbon catabolite repression. Using a fluorescent reporter, we confirmed that bacteria inside macrophages do sense glycolytic flux. Together, these findings show that the nutrients *S. aureus* must scavenge are dictated by the sugar available in its intracellular niche, and they identify high-affinity proline transport as a potential therapeutic target.

## Introduction

*Staphylococcus aureus* is a Gram-positive bacterial pathogen that spreads in both hospitals and the community, and it poses a major global health burden [1]. Of concern, *S. aureus* persistently colonizes approximately 30% of individuals and transiently colonizes a further 20–30%, occupying the anterior nares, skin, and other mucosal surfaces [2]. Following colonization, *S. aureus* can transition from commensal to pathogen and cause a wide array of human diseases, from mild skin and soft tissue infections such as impetigo to life-threatening conditions such as pneumonia and endocarditis [3]. Strains of *S. aureus*, such as methicillin-resistant *S. aureus* (MRSA), also resist many clinically relevant antibiotics, limiting treatment options and worsening patient outcomes [3]. MRSA is increasingly prevalent in both developed and developing nations and accounted for 30% of all *S. aureus* bacteremia infections in 2022 [4]. Although the mechanisms underlying *S. aureus* pathogenesis are not fully understood, it is clear that *S. aureus* encodes an extensive repertoire of virulence factors that contribute to its pathogenic potential and allow it to evade host immunity [5].

Macrophages are key innate immune cells that combat bacterial infection and are among the first immune cells to encounter *S. aureus* [6]. Their capacity for phagocytosis underpins this role. During phagocytosis, receptor binding allows macrophages to engage and internalize bacterial targets into a membrane-bound vacuole termed the phagosome [7]. Although nascent phagosomes are benign, they mature rapidly through a choreographed sequence of interactions with the endolysosomal network, ultimately becoming nutrient-depleted, highly acidic, antimicrobial organelles termed phagolysosomes [6]. While most non-pathogenic bacteria are eradicated within macrophage phagolysosomes, *S. aureus* evades killing and proliferates in a subset of macrophages [8–10]. *S. aureus* proliferation within macrophages begins approximately 8 h post-infection (hpi), a delay that may reflect bacterial adaptation to the intracellular milieu [9]. The genes required by *S. aureus* for survival and growth within macrophages remain incompletely defined. Recent work, for example, has shown that *mprF*, which encodes a lysinyl transferase that confers resistance to antimicrobial peptides, contributes to intracellular fitness [11,12]. Replication in this niche also requires that *S. aureus* acquire nutrients, including amino acids for which it is auxotrophic or that are scarce within the phagosome. Consistent with this, *S. aureus* requires high-affinity branched-chain amino acid (BCAA) transport to replicate within macrophages [13].

Proline is a critical amino acid for *S. aureus* during infection, and disrupting *S. aureus* proline acquisition markedly impairs pathogenesis [14]. *S. aureus* obtains proline through direct transport, through biosynthesis, or by degrading proline-containing proteins and importing the resulting peptides [14–16]. The phagosome lumen is presumed to be proline-limited, yet how *S. aureus* satisfies its requirement for proline in this niche is not known. While the literature indicates that *S. aureus* contains 5 transporters for proline [14,17–24] (Fig. 1), recent evidence demonstrated that two, PutP and ProT, are the most prominent in mediating proline uptake from the environment under physiological conditions [14]. There is limited data to conclusively demonstrate the function of ProP in proline transport, but it is thought to be functional at high proline concentrations and thus likely a low-affinity transporter [25], while the OpuC and OpuD transporters are the main transporters for carnitine and betaine [23,24], respectively, and proline may only represent a secondary substrate. *S. aureus* can also synthesize proline, a pathway in which the pyrroline-5-carboxylate reductase ProC catalyzes the final step. The expression of several enzymes in this pathway, including RocD and RocF, are subject to CcpA-mediated carbon catabolite repression (CCR) [15]. When fructose-1,6-bisphosphate (FBP), a glycolytic intermediate, accumulates, it activates HPr kinase/phosphorylase (HPrK/P), which phosphorylates the histidine-containing phosphocarrier protein (HPr); phosphorylated HPr then complexes with CcpA and binds CRE elements in the promoters of CcpA-regulated genes [15]. The capacity of *S. aureus* to synthesize proline is therefore governed by carbon source availability: in the presence of glucose, proline biosynthesis is largely repressed, and proline acquisition depends on transport from the surroundings [14]. *S. aureus* also encodes multiple oligopeptide transporters, and *in vivo,* oligopeptide transporter 3 (Opp3) has been shown to transport proline-containing peptides derived from collagen [16]. How *S. aureus* obtains proline within macrophages is unknown, and each of these routes could plausibly contribute. Although the phagosome is proteolytic, lysosomal peptide transporters may be retained on the *S. aureus-*containing phagosome (SaCP) and could remove free peptides from this niche [26,27]. The SaCP is nonetheless a degradative compartment that could contain peptides that *S. aureus* might usurp to meet its requirement for proline, among other amino acids [28]. High-affinity transport through ProT and PutP might also support growth by allowing *S. aureus* to counter host amino acid transporters such as SLC36A1 that might extrude proline from the phagosome lumen [29]. Finally, because lysosomal sugar transporters are expected to deplete phagosomal glucose, *S. aureus* might instead synthesize proline within the phagosome lumen [30,31].

**FIG 1.**
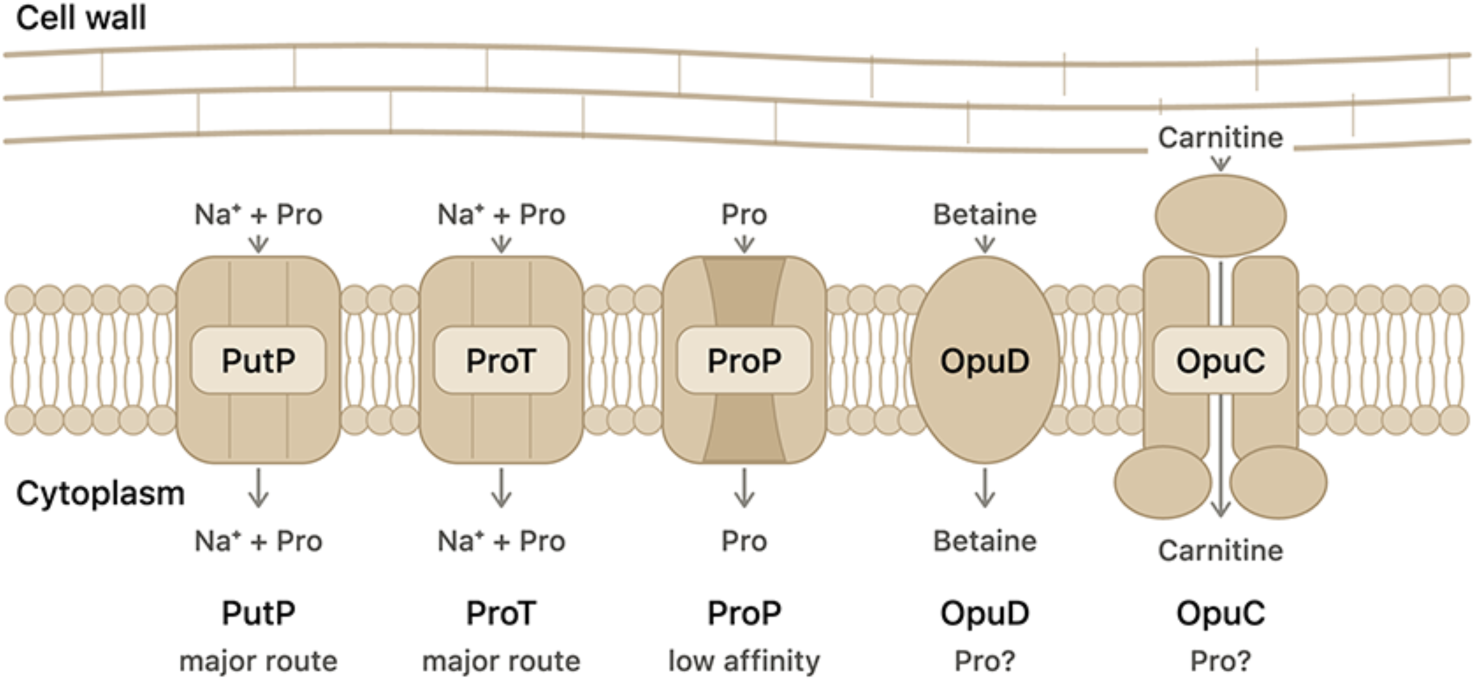
Schematic depicting known and suspected Proline transporters in *S. aureus*. PutP and ProT belong to the solute/sodium symporter (SSS) family, ProP belongs to the major facilitator superfamily (MFS) and transport is coupled to protons, OpuD is in the betaine/carnitine/choline transporter (BCCT) family, and OpuC is a member of the ABC superfamily with energy coupled to the hydrolysis of ATP.

Here, we define how proline is acquired by *S. aureus* within macrophages. We show that *S. aureus* lacking the high-affinity proline transporters PutP and ProT is restricted in growth within murine and human macrophages. Inactivation of the *ccpA* gene in *S. aureus* lacking ProT and PutP rescues this defect, indicating that *S. aureus* experiences CCR inside macrophages. This was corroborated with a genetically encoded fluorescent reporter, which showed that GFP expression driven by the *rocD* promoter is repressed in WT *S. aureus* relative to a *ccpA* mutant within macrophages. Finally, *ccpA* inactivation rescues intracellular growth of ProT/PutP-deficient *S. aureus* through restored proline biosynthesis, because inactivating the proline biosynthesis gene *proC* in a *proT*, *putP, ccpA* mutant abolishes growth. Taken together, these findings establish that *S. aureus* relies on high-affinity proline transport to grow inside macrophages and that the SaCP contains sufficient glycolytic flux to impose CCR. Antagonizing proline transport may therefore be a route to limiting the ability of *S. aureus* to persist in an intracellular reservoir.

## Results

### *S. aureus* derives proline from within macrophages to support growth

As a first step toward understanding how *S. aureus* meets its requirement for proline within macrophages, we asked whether the bacteria synthesize proline intracellularly or acquire it from the infected macrophage. To this end, we used a *proC*::Tn mutant of *S. aureus* USA300, which is predicted to be unable to synthesize proline [15]. To confirm this anticipated phenotype, we performed *in vitro* growth analyses in chemically defined medium (CDM) with and without proline. These experiments showed that *proC*::Tn *S. aureus* failed to grow in CDM lacking proline, irrespective of carbon source, consistent with an inability to synthesize proline (Fig. 2A). In contrast, WT *S. aureus* grown in the same medium proliferated with succinate but not glucose, consistent with CcpA-dependent regulation of proline biosynthesis (Fig. 2A). We next used the *proC*::Tn strain in gentamicin protection assays with RAW 264.7 macrophages and primary human M-CSF-derived macrophages. Neither WT nor *proC-*deficient *S. aureus* was restricted by human or murine macrophages, whereas a *brnQ1* mutant, included as a growth-restricted control, failed to proliferate [13] (Fig. 2B and C). Since the *proC:*:Tn strain cannot synthesize proline, these findings indicate that proline synthesis by otherwise WT *S. aureus* is dispensable for growth within macrophages.

**FIG. 2.**
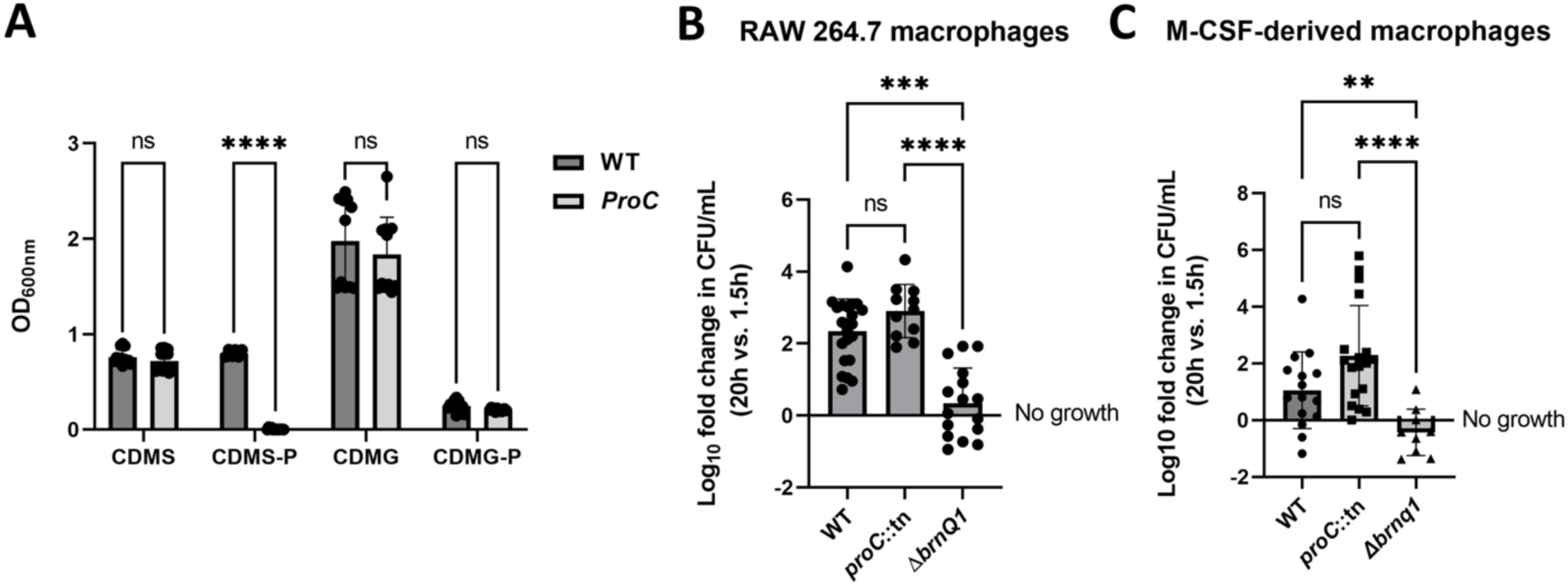
*S. aureus* derives proline from within macrophages to support growth. (**A**) WT and *proC*::Tn *S. aureus* grown overnight in tryptic soy broth (TSB) were diluted to an OD_600_ of 0.01, subcultured in chemically defined media with succinate (CDM-S), chemically defined media with succinate lacking proline (CDM-SP), chemically defined media with glucose (CDM-G), and chemically defined media with glucose lacking proline (CDM-GP), and grown overnight. n = 12 and the bars represent the mean OD_600_ readings ± S.D. at 24 h post-inoculation. Statistical significance was determined by a two-way ANOVA with Šídák’s *post hoc* comparison. ns = not significant, **** p ≤ 0.0001. In (**B**) and (**C**), the indicated strains were grown overnight in TSB and then used to infect RAW and human macrophages at a multiplicity of infection (MOI) of 2 and 5, respectively. Data are shown as mean Log_10_ fold change ± S.D. for the CFU/mL at 20 hpi relative to 1.5 hpi for each strain. In panel (**B**), sample sizes were n = 21 for WT, n = 11 for *proC*::Tn, and n = 16 for *Δbrnq1*. Statistical significance was determined by a one-way ANOVA with Dunnett’s *post hoc* comparison. In (**C**), biological replicates consisted of n = 15 for WT, n = 18 for *proC*::Tn, and n = 9 for *Δbrnq1* that were used to infect macrophages derived from 3 independent donors. Statistical significance was determined by a two-way ANOVA with Tukey’s *post hoc* comparison. ns = not significant, * p ≤ 0.05, ** p ≤ 0.01, *** p ≤ 0.001, **** p ≤ 0.0001.

### *S. aureus* lacking the high-affinity proline transporters ProT and PutP is restricted by macrophages

That macrophages do not restrict the *proC*::Tn strain indicates that the bacteria extract proline from the macrophage to support growth. We reasoned that, within this niche, *S. aureus* could (i) import free proline from the phagosome lumen through the high-affinity transporters PutP and ProT, (ii) obtain proline through peptide transport within the SaCP, or (iii) use both routes. To distinguish between these possibilities, we constructed mutants of *S. aureus* USA300 lacking either *putP* or *proT* alone, or a double mutant lacking *putP* and *proT* (Δ2). *In vitro* growth analysis revealed that the Δ2 strain is attenuated for growth in the chemically defined medium RPMI, whereas mutants retaining one functional high-affinity transporter grew like WT (Fig. 3A). Similarly, single mutants of *putP* or *proT* were not restricted for growth in murine RAW 264.7 macrophages. In contrast, the Δ2 strain proliferated significantly less in RAW 264.7 macrophages and was severely restricted by primary human M-CSF-derived macrophages (Fig. 3B and C). The inability of the Δ2 strain to proliferate inside primary human macrophages was confirmed using a fluorescence-based proliferation assay and confocal microscopy [32]. At 20 hpi, Δ2 retained the proliferation dye, indicating a failure to replicate within macrophages (Fig. 3D). This contrasts with WT *S. aureus,* where clusters of bacteria within human macrophages were GFP-positive yet proliferation dye-negative (Fig. 3D). Notably, *in vitro* growth analyses of the Δ2 strain demonstrated that proline biosynthesis remains functional and is sufficient to support growth (Fig. 3E). Together, these data indicate that *S. aureus* uses high-affinity transport to obtain proline for growth within macrophages, and that proline biosynthesis remains intact in a *putP, proT* double mutant.

**FIG. 3.**
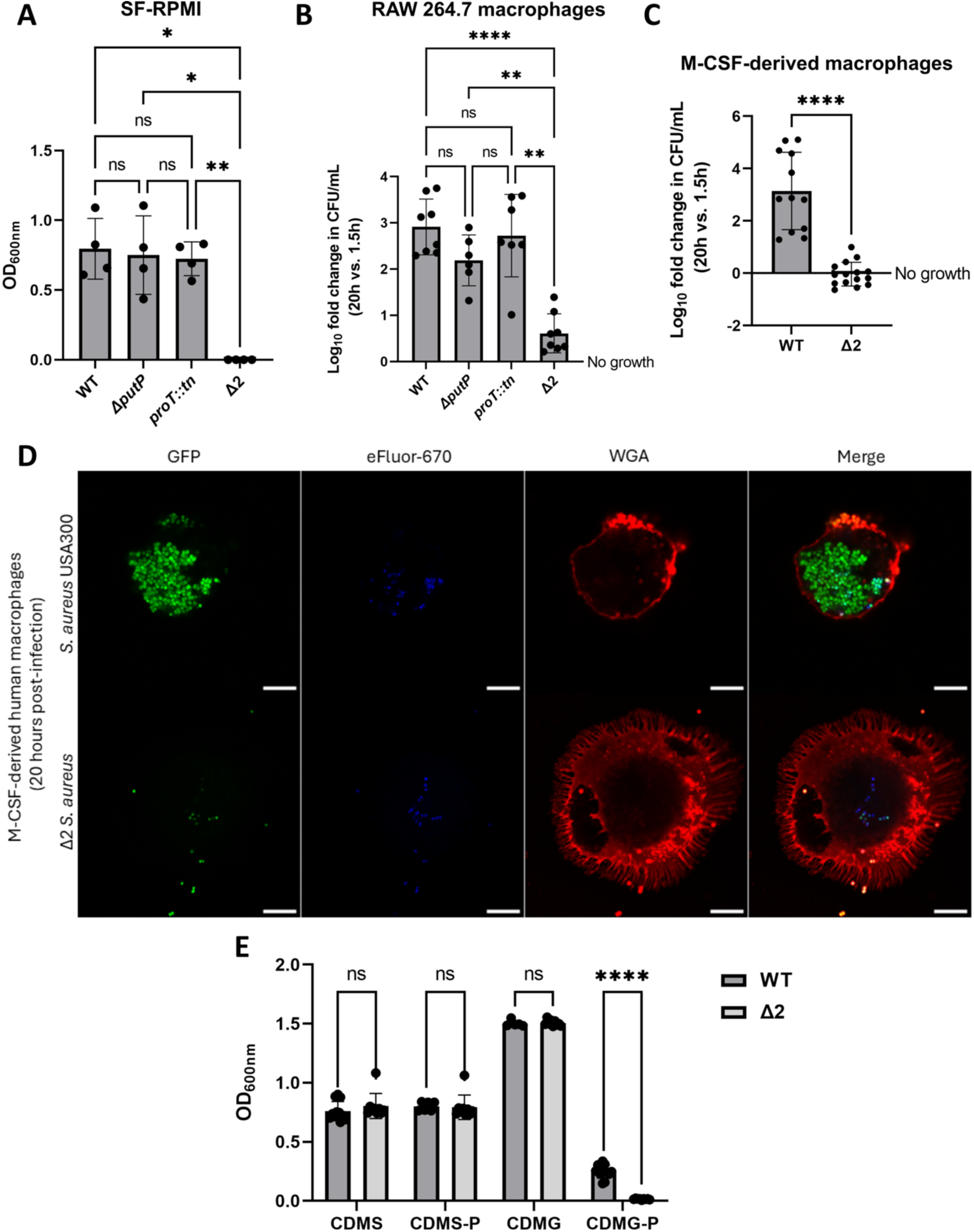
*S. aureus* lacking the high-affinity proline transporters ProT and PutP can use proline biosynthesis but is restricted by macrophages. **(A)** The indicated strains were grown in tryptic soy broth (TSB) overnight, diluted to an OD_600_ of 0.01, and subcultured overnight in serum-free RPMI (SF-RPMI). n = 4, and the bars represent the mean OD_600_ readings ± S.D. at 24 h post-inoculation. Statistical significance was determined by a one-way ANOVA with Dunnett’s *post hoc* comparison. ns = not significant, * p ≤ 0.05, ** p ≤ 0.01. In (**B**) and (**C**), the ability of RAW and human macrophages to restrict Δ2 *S. aureus,* respectively, is shown. The indicated strains were grown overnight in TSB and then used to infect RAW and human macrophages at a multiplicity of infection (MOI) of 2 and 5, respectively. Data are shown as mean Log_10_ fold change ± S.D. for the CFU/mL at 20 hpi relative to 1.5 hpi for each strain. In (**B**), samples sizes were n = 8 for WT and Δ2, n = 6 for *ΔputP*, and n = 7 for *proT*::Tn. Statistical significance was determined by a one-way ANOVA with Dunnett’s *post hoc* comparison. In panel (**C**), biological replicates consisted of n = 12 for WT and n = 15 for Δ2 which were used to infect macrophages derived from 3 independent donors. Statistical significance was determined by a Mann-Whitney test. ns = not significant, ** p ≤ 0.01, **** p ≤ 0.0001. (**D**) Representative fluorescent images depict proliferative WT *S. aureus* and non-proliferative Δ2 *S. aureus.* Listed strains carrying pCG44 (GFP-vector) were grown overnight in TSB, combined with proliferation dye (eFluor-670), and used to infect human macrophages grown on glass coverslips at an MOI of 30. At 20 hpi, the plasmalemma of infected macrophages was stained with tetramethyl rhodamine isothiocyanate conjugated with wheat germ agglutinin (TMR-WGA). (Red: TMR-WGA, Green: *S. aureus*, Blue: *S. aureus*). Replicating bacteria are indicated as GFP-positive but proliferation dye-negative. Scale bars equal 10 µm. (**E**) WT and Δ2 *S. aureus* were grown in TSB overnight, diluted to an OD_600_ of 0.01, and subcultured overnight in chemically defined media with succinate (CDM-S), chemically defined media with succinate, lacking proline (CDM-SP), chemically defined media with glucose (CDM-G), and chemically defined media with glucose, lacking proline (CDM-GP). n = 12, and the bars represent the mean OD_600_ readings ± S.D. at 24 h post-inoculation. Statistical significance was determined by a two-way ANOVA with Šídák’s *post hoc* comparison. ns = not significant, **** p ≤ 0.0001.

### Proline supplementation reverses the growth defects of Δ2 *S. aureus*

To establish that the growth defects of the Δ2 strain arise from proline starvation, we performed proline add-back experiments. The Δ2 strain was grown in SF-RPMI alone or supplemented with 340 µM proline, 680 µM proline, 5% (v/v) FBS, or 0.1% (w/v) tryptone. Relative to RPMI alone, which contains 174 µM proline, supplementing with both 340 µM and 680 µM proline rescued growth, as did tryptone (Fig. 4A). Supplementation with 5% FBS, however, failed to rescue growth *in vitro*, indicating that FBS provides insufficient proline or peptides to meet the growth requirements of the Δ2 strain (Fig. 4A). These data establish that the *in vitro* growth defect of the Δ2 strain is proline dependent. We next asked whether proline supplementation could likewise rescue the Δ2 strain within macrophages, reasoning that since macrophages are highly pinocytic, this functionality would deliver large amounts of fluid-phase material to lysosomes and to SaCPs [13,33]. RAW 264.7 macrophages were infected with the Δ2 strain and, after gentamicin treatment, incubated in SF-RPMI alone or RPMI supplemented with either 340 µM or 680 µM proline, or 5% FBS. The Δ2 mutant strain was again restricted by RAW 264.7 macrophages, and supplementation with free proline, but not with 5% (v/v) FBS, improved growth of the Δ2 strain (Fig. 4B). These observations were recapitulated in primary human M-CSF-derived macrophages, where added proline allowed the Δ2 mutant to overcome growth restriction (Fig. 4C). To confirm that this growth is initiated intracellularly, we performed fluorescence-based proliferation assays. In the presence of proline, GFP-expressing, proliferation dye-negative Δ2 bacteria were observed growing in clusters, and these bacteria were refractory to TRITC-WGA staining, confirming that they are intracellular (Fig. 4D). Together, these results confirm that the Δ2 strain exists in a proline-depleted niche *in cellulo*.

**FIG. 4.**
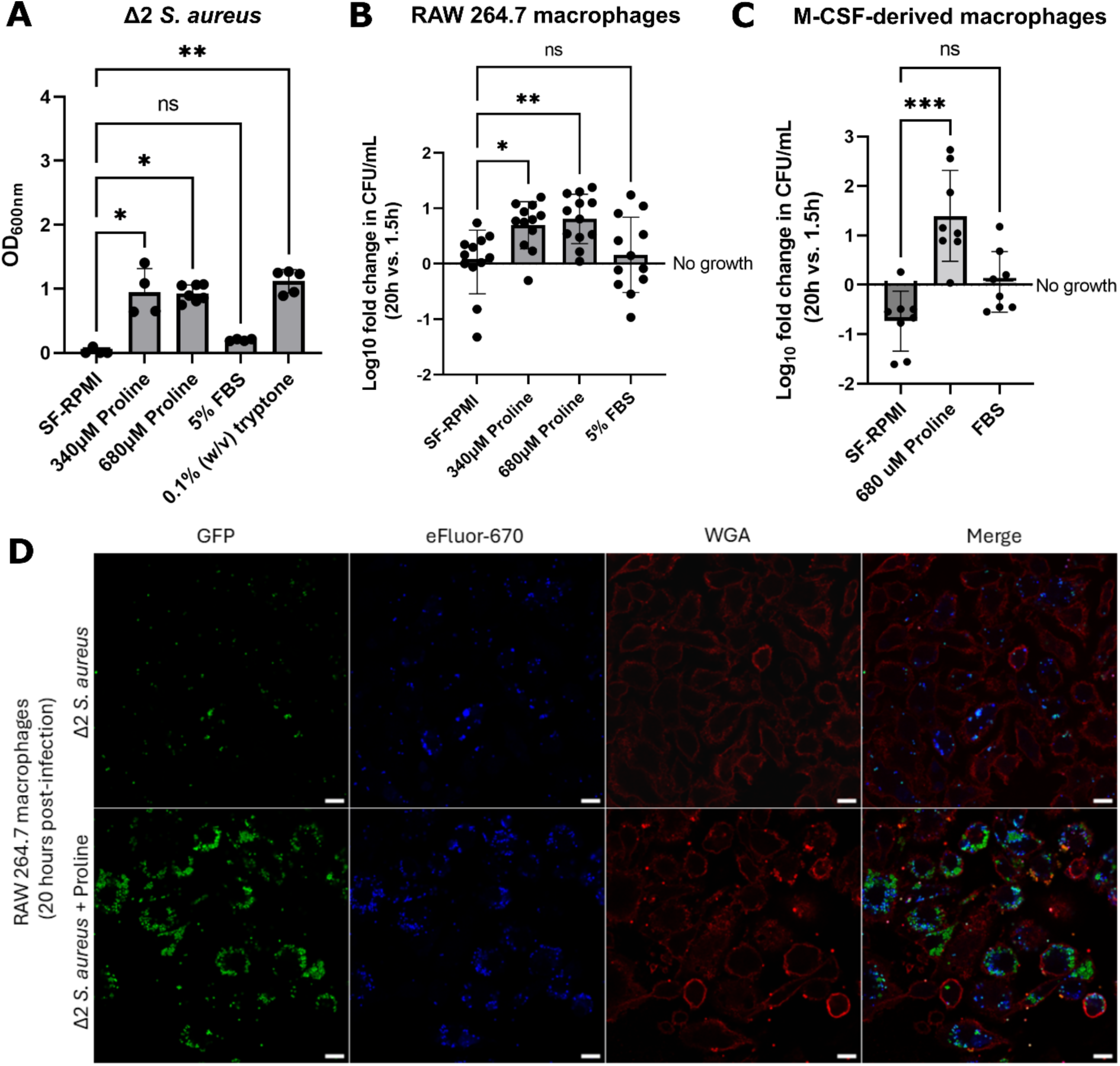
The growth defects displayed by Δ2 *S. aureus* can be reversed by proline supplementation. (**A**) The indicated strains were grown overnight in tryptic soy broth (TSB) and subcultured into serum-free RPMI (SF-RPMI), SF-RPMI with 340 µM or 680 µM proline, 0.1% tryptone (w/v), or 5% fetal bovine serum (FBS), at an OD_600_ of 0.01, and grown overnight. Samples sizes were n = 4 for SF-RPMI, 340 µM proline, and 5% FBS, n = 7 for 680 µM, and n = 5 for 0.1% (w/v) tryptone, and the bars represent the mean OD_600_ readings ± S.D. at 24 h post-inoculation. Statistical significance was determined by a one-way ANOVA with Dunn’s *post hoc* comparison. ns = not significant * p ≤ 0.05, ** p ≤ 0.01. In (**B**) and (**C**), proline supplementation rescues the growth of Δ2 *S. aureus* within macrophages. The listed strains were grown overnight in TSB and then used to infect RAW and human macrophages at a multiplicity of infection (MOI) of 2 and 5, respectively. Following gentamicin treatment, macrophages were incubated in SF-RPMI, SF-RPMI with 340 µM or 680 µM proline, or 5% FBS. Data are shown as mean Log_10_ fold-change ± S.D. for the CFU/mL at 20 hpi relative to 1.5 hpi for each strain. In panel (**B**) n = 12, and statistical significance was determined by a one-way ANOVA with Dunn’s *post hoc* comparison. In (**C**), these data derive from 8 biological replicate infections with macrophages derived from 3 independent donors. Statistical significance was determined through a one-way ANOVA with Tukey’s *post hoc* comparison. ns = not significant, * p ≤ 0.05, ** p ≤ 0.01, *** p ≤ 0.001. (**D**) Representative images of Δ2 *S. aureus* depicting intracellular growth being rescued when incubated in proline-rich media, in RAW 264.7 macrophages. Δ2 *S. aureus* transformed with pCG44 (GFP-vector) was grown overnight in TSB, combined with proliferation dye (eFluor-670nm), and used to infect RAW macrophages grown on glass coverslips at an MOI of 30. Following gentamycin treatment, infected macrophages were incubated in SF-RPMI with 680 µM proline or 5% FBS. At 20 hpi, the plasmalemma of infected macrophages was stained with tetramethyl rhodamine isothiocyanate conjugated with wheat germ agglutinin (TMR-WGA). (Red: TMR-WGA, Green: *S. aureus*, Blue: *S. aureus*). Replicating bacteria are indicated as GFP-positive but proliferation dye-negative. Scale bars equal 10 µm.

### Inactivation of the carbon catabolite control protein A gene (*ccpA*) rescues growth of *putP*/*proT*-deficient *S. aureus* in macrophages and in monoculture

The capacity of *S. aureus* to synthesize proline is regulated by the gene *ccpA,* which encodes carbon catabolite control protein A (CcpA) [15]. CcpA represses *rocD* and *rocF,* which are required for proline biosynthesis (Fig. 5), in a glucose-dependent manner, such that their transcription is reduced in high-glucose environments [15]. That the Δ2 strain failed to grow in macrophages suggests that the bacteria do not synthesize proline in this niche, and that they may be experiencing CCR while intracellular. To test this, we created a *ccpA* mutant in otherwise WT *S. aureus* USA300, as well as in the *proT-putP*-deficient strain Δ2, the latter giving rise to a strain we designate Δ3. Culture of Δ2 and Δ3 strains in SF-RPMI revealed that the Δ3 strain grew substantially better than the Δ2 strain, albeit less well than WT *S. aureus* (Fig. 6A). To determine whether *S. aureus* Δ3 could also grow intracellularly, we performed infection assays in RAW 264.7 and primary human M-CSF-derived macrophages (Fig. 6B and C). In both murine and human macrophages, inactivation of *ccpA* rescued the defect in the proliferative capacity of the Δ2 strain, allowing the bacteria to grow out of macrophages to near-WT levels (Fig. 6B and C). To confirm that the Δ3 strain initiates growth within macrophages, we performed an intracellular proliferation assay, which identified GFP-positive, proliferation dye-negative Δ3 bacteria in RAW 264.7 murine macrophages (Fig. 6D). Together, these data indicate that *ccpA* inactivation rescues the growth defect of the Δ2 strain, in agreement with the hypothesis that *S. aureus* experiences CCR within the SaCP and that this niche contains sufficient glycolytic flux, presumably via glucose, to drive CcpA-dependent repression of proline biosynthesis.

**FIG. 5.**
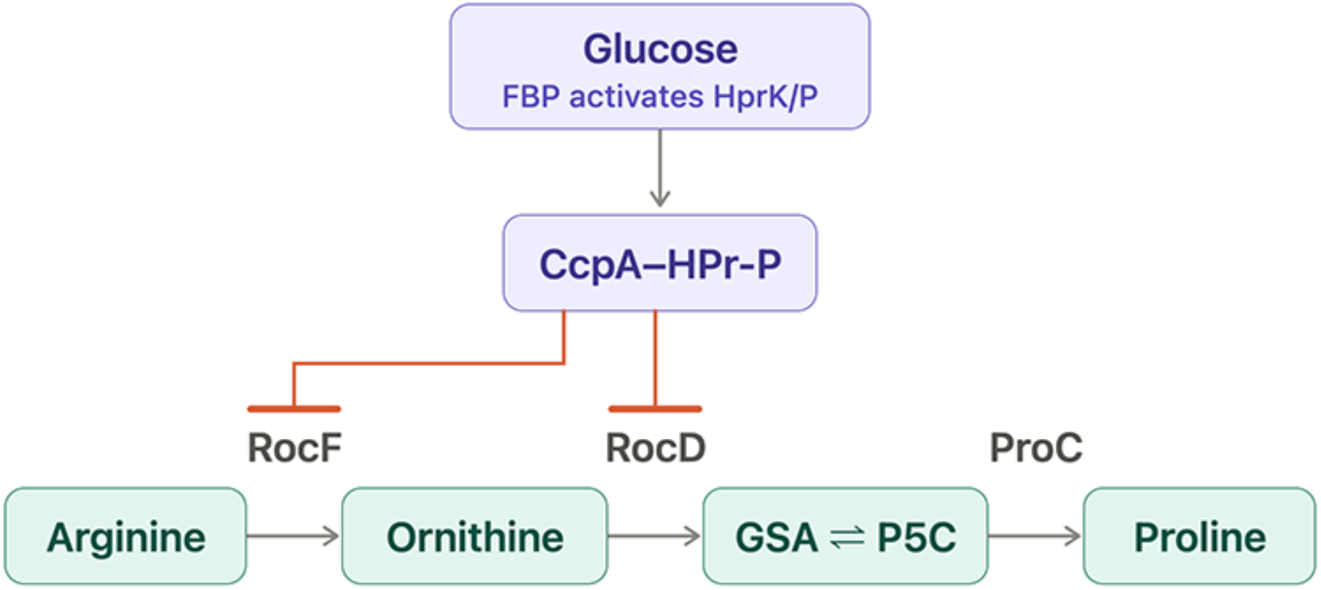
Glycolytic flux activates CcpA to block synthesis of proline. The pathway depicts the FBP-dependent activation of CcpA via HprK/P. CcpA, allosterically activated when bound to the phosphorylated form of Hpr at a Ser residue, binds upstream of *rocF* and *rocD* genes to repress transcription. The net effect is the blockade of Arginine conversion to Proline. FBP, fructose-1,6-bisphosphate; HPr, histidine-containing phosphocarrier protein; GSA, glutamate-5-semialdehyde; P5C, Δ^1^-pyrroline-5-carboxylate. The conversion between GSA and P5C is spontaneous.

**FIG. 6.**
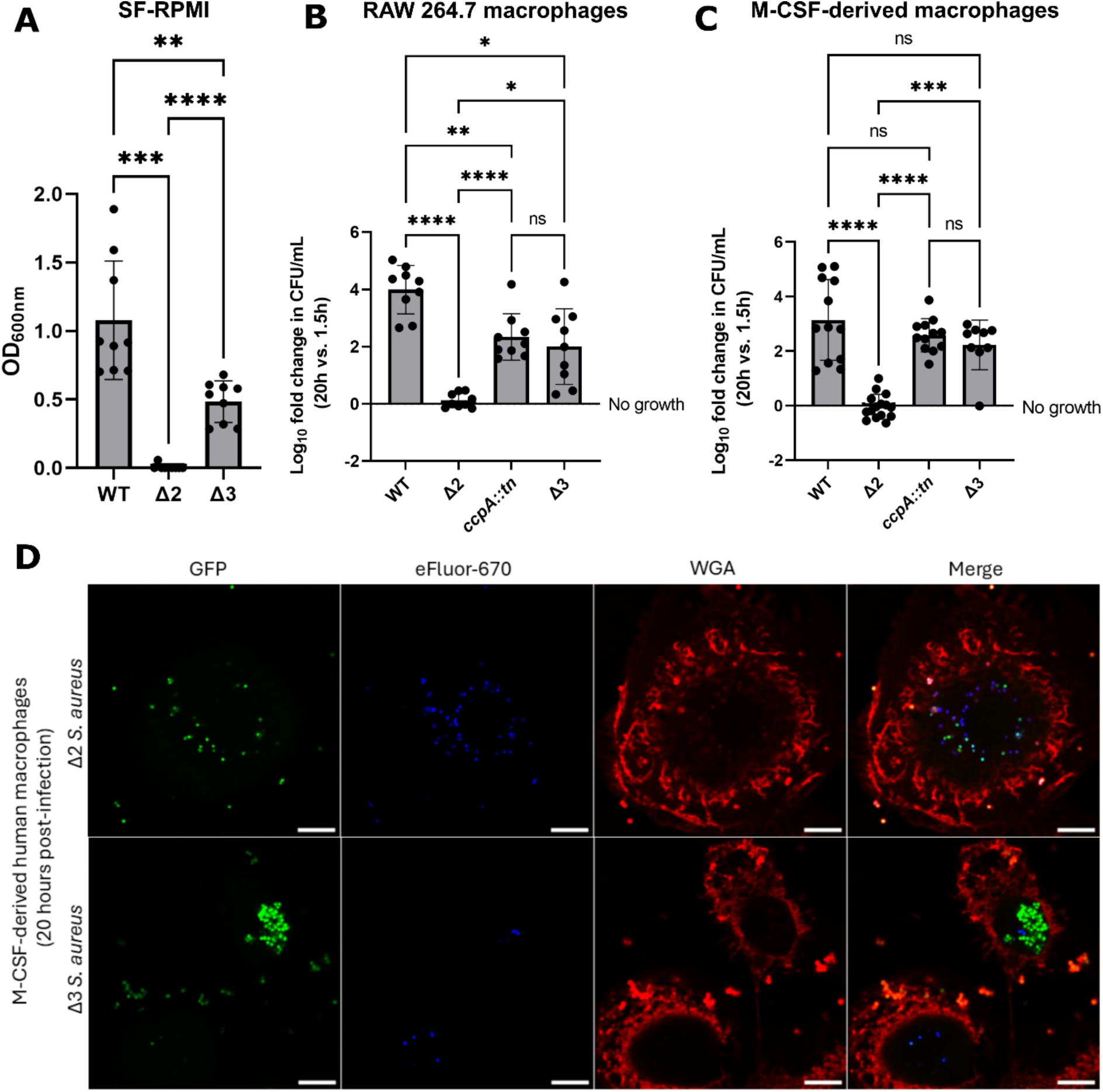
Inactivation of the carbon catabolite control protein A gene (*ccpA*) rescues the growth of *putP*/*proT* deficient *S. aureus* in macrophages and monoculture. **(A)** The indicated strains were grown in tryptic soy broth (TSB) overnight and subcultured in serum-free RPMI (SF-RPMI) at an OD_600_ of 0.01. n = 9, and the bars represent the mean OD_600_ readings ± S.D. at 24 h post-inoculation. Statistical significance was determined by a one-way ANOVA with Dunnett’s *post hoc* comparison. ** p ≤ 0.01, *** p ≤ 0.001, **** p ≤ 0.0001. In (**B**) and (**C**), the listed strains were grown overnight in TSB and then used to infect RAW and human macrophages at a multiplicity of infection (MOI) of 2 and 5, respectively. Data are shown as mean Log_10_ fold-change ± S.D. for the CFU/mL at 20 hpi relative to 1.5 hpi for each strain. In panel (**B**) n = 9 and in (**C**), samples sizes consist of n = 12 for WT and *ccpA*::Tn, n = 15 for Δ2, and n = 9 for Δ3, these data derive from infections with macrophages derived from 3 independent donors. Statistical significance was determined by a one-way ANOVA with Dunnett’s *post hoc* comparison. ns = not significant, * p ≤ 0.05, ** p ≤ 0.01, *** p ≤ 0.001, **** p ≤ 0.0001. (**D**) Representative images depict proliferative Δ3 *S. aureus* within human macrophages. Δ3 *S. aureus* transformed with pCG44 (GFP-vector) was grown overnight in TSB, combined with proliferation dye (eFluor-670nm), and used to infect primary human M-CSF-derived macrophages grown on glass coverslips at an MOI of 30. At 20 hpi, the plasmalemma of infected macrophages was stained with tetramethyl rhodamine isothiocyanate conjugated with wheat germ agglutinin (TMR-WGA). (Red: LAMP-1/TMR-WGA, Green: *S. aureus*, Blue: *S. aureus*). Replicating bacteria are indicated as GFP-positive but proliferation dye-negative. Scale bars equal 10 µm.

### *ccpA* inactivation rescues *putP*/*proT*-deficient *S. aureus* growth in macrophages through restored proline biosynthesis

That *ccpA* inactivation rescues the proline-dependent growth of the Δ2 strain suggests that proline biosynthesis is otherwise blocked by CCR, both in macrophages and in RPMI. To test whether the improved growth of the Δ3 strain, versus the Δ2 strain, reflects de-repression of proline biosynthesis, we next sought to inactivate the *proC* gene, which encodes the enzyme catalyzing the final step of proline biosynthesis (Fig. 5). Thus, *proC* was inactivated in the Δ3 background, creating a *ΔputP proT*::Tn *ccpA*::Tet *proC*::Ery mutant (strain Δ4), and growth of Δ4 was evaluated both *in vitro* and *in cellulo*. While WT *and* Δ3 strains grew similarly in SF-RPMI, the Δ4 strain, which lacks *proC*, failed to grow, indicating that the improved growth of the Δ3 strain depends upon proline biosynthesis (Fig. 7A). In SF-RPMI, 340 µM proline did not rescue growth of the Δ4 strain; 680 µM proline improved growth only modestly, whereas 1.3 mM and 2.6 mM proline improved growth significantly, presumably through low-affinity proline uptake systems [34]. Tryptone (0.1% (w/v)), a source of peptides, also significantly enhanced the growth of the Δ4 strain (Fig. 7B). Together, these data indicate that the Δ4 strain can grow on peptide-derived proline but is severely impaired in its ability to use free proline at concentrations ≤680 µM, at least under our growth conditions.

**FIG. 7.**
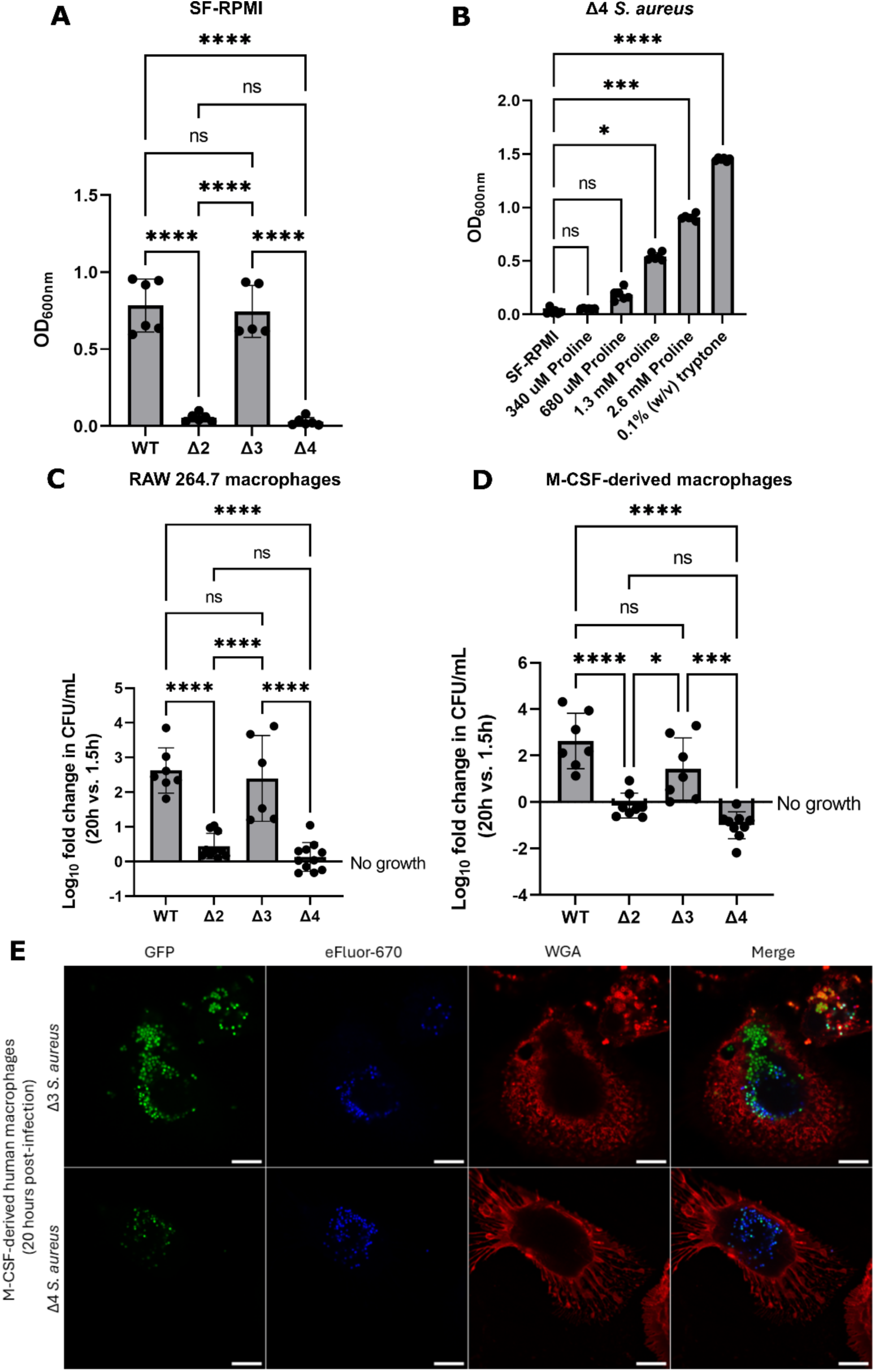
*ccpA* inactivation rescues *putP*/*proT* deficient *S. aureus* growth in macrophages due to proline biosynthesis. (**A**) The indicated strains were grown in tryptic soy broth (TSB) overnight and subcultured in serum-free RPMI (SF-RPMI) at an OD_600_ of 0.01. n = 9, and the bars represent the mean OD_600_ readings ± S.D. at 24 h post-inoculation. Statistical significance was determined by a one-way ANOVA with Tukey’s *post hoc* comparison. ns = not significant, **** p ≤ 0.0001. (**B**) Δ4 *S. aureus* was grown in TSB overnight and subcultured in SF-RPMI alone, or SF-RPMI supplemented with 340 µM, 680 µM, 1.3 mM, or 2.6 mM proline, or 0.1% tryptone, at an OD_600_ of 0.01 and grown overnight. n = 6 and statistical significance was determined by a one-way ANOVA with Dunn’s *post hoc* comparison. ns = not significant, * p ≤ 0.05, *** p ≤ 0.001, **** p ≤ 0.0001. In (**C**) and (**D**), the indicated strains were grown overnight in TSB and then used to infect RAW and human macrophages at a multiplicity of infection (MOI) of 2 and 5, respectively. Data are shown as mean Log_10_ fold change ± S.D. for the CFU/mL at 20 hpi relative to 1.5 hpi for each bacterial strain. In panel (**C**), sample sizes were n = 7 for WT, n = 10 for Δ2, n = 6 for Δ3, and n = 11 for Δ4. In (**D**), n = 7 for WT and Δ3, n = 8 for Δ2, and n = 9 for Δ4, which were used to infect macrophages derived from 3 independent donors. Statistical significance was determined by a one-way ANOVA with Tukey’s *post hoc* comparison. ns = not significant, * p ≤ 0.05, *** p ≤ 0.001, **** p ≤ 0.0001. (**E**) Representative images depict non-proliferative Δ4 *S. aureus* within human macrophages. Δ4 *S. aureus* transformed with pCG44 (GFP-vector) was grown overnight in TSB, combined with proliferation dye (eFluor-670), and used to infect primary human M-CSF-derived macrophages grown on glass coverslips at an MOI of 30. At 20 hpi, the plasmalemma of infected macrophages was stained with tetramethyl rhodamine isothiocyanate conjugated with wheat germ agglutinin (TMR-WGA). (Red: LAMP-1/TMR-WGA, Green: *S. aureus*, Blue: *S. aureus*). Replicating bacteria are indicated as GFP-positive but proliferation dye-negative. Scale bars equal 10 µm.

We next used these strains to infect RAW 264.7 and human macrophages. Δ4 was restricted by macrophages and lost viability in primary human cells (Fig. 7C and D). Consistent with this, confocal microscopy showed that the Δ4 strain had failed to replicate within primary human macrophages by 20 hpi, as indicated by retention of the proliferation dye on the bacteria (Fig. 7E). In contrast, Δ3 bacteria were replicating at this time point, forming intracellular populations of GFP-positive, proliferation dye-negative bacteria (Fig. 7E). Our combined data thus far support the contention that the *S. aureus*-containing phagosome is proline-limited and that, in the absence of high-affinity proline transport, the bacteria cannot induce proline synthesis because of CcpA activity and carbon catabolite repression.

### A CcpA-regulated GFP reporter shows that *S. aureus* experiences CCR within macrophages

That *ccpA* inactivation is required for growth of the Δ2 strain supports the idea that the bacteria experience CCR within the macrophage. To test this directly, we fused the promoter of *rocD*, a CcpA-regulated gene (Fig. 5), to GFP, creating the plasmid procD::GFP [15]. With this plasmid, WT *S. aureus* should express GFP as a function of carbon source and CcpA activity. It would follow that, under CCR, GFP expression should fall, whereas in a CcpA*-*deficient *S. aureus* strain, or in WT not experiencing CCR, GFP expression should rise. The vector also carries mCherry expressed constitutively from the *sarA* promoter of *S. aureus*, allowing normalization of fluorescence measurements. To confirm that procD::GFP behaves as intended, WT and *ccpA*::Tn *S. aureus* carrying procD::GFP were assessed for growth and GFP expression in CDM-S or CDM-G. GFP expression in WT *S. aureus* tracked the carbon source, falling markedly with glucose relative to succinate (Fig. 8A and B). In contrast, GFP expression in CcpA-deficient *S. aureus* was significantly increased irrespective of carbon source (Fig. 8A and B). These data confirm that GFP expression from procD::GFP is controlled by CCR. We next asked whether *S. aureus* experiences CCR within macrophage phagosomes. WT and the *ccpA* mutant carrying procD::GFP were labelled with a proliferation dye and used to infect RAW 264.7 macrophages, which were imaged at 1.5, 6, and 12 hpi. GFP signal was significantly increased in the *ccpA* mutant relative to WT at 12 hpi (Fig. 8C). Quantification confirmed that the GFP/mCherry ratio was significantly greater in CcpA*-*deficient *S. aureus* than in WT at every time point tested (Fig. 8D). GFP expression did not change over time in WT *S. aureus,* indicating that WT did not de-repress the *rocD* promoter over the 12 h infection. Together with the requirement for CcpA inactivation to restore growth of *S. aureus* lacking ProT and PutP, these data indicate that, inside the macrophage, *S. aureus* experiences carbon catabolite repression, presumably because enough glycolytic substrates (e.g. glucose) are available in this niche.

**FIG. 8.**
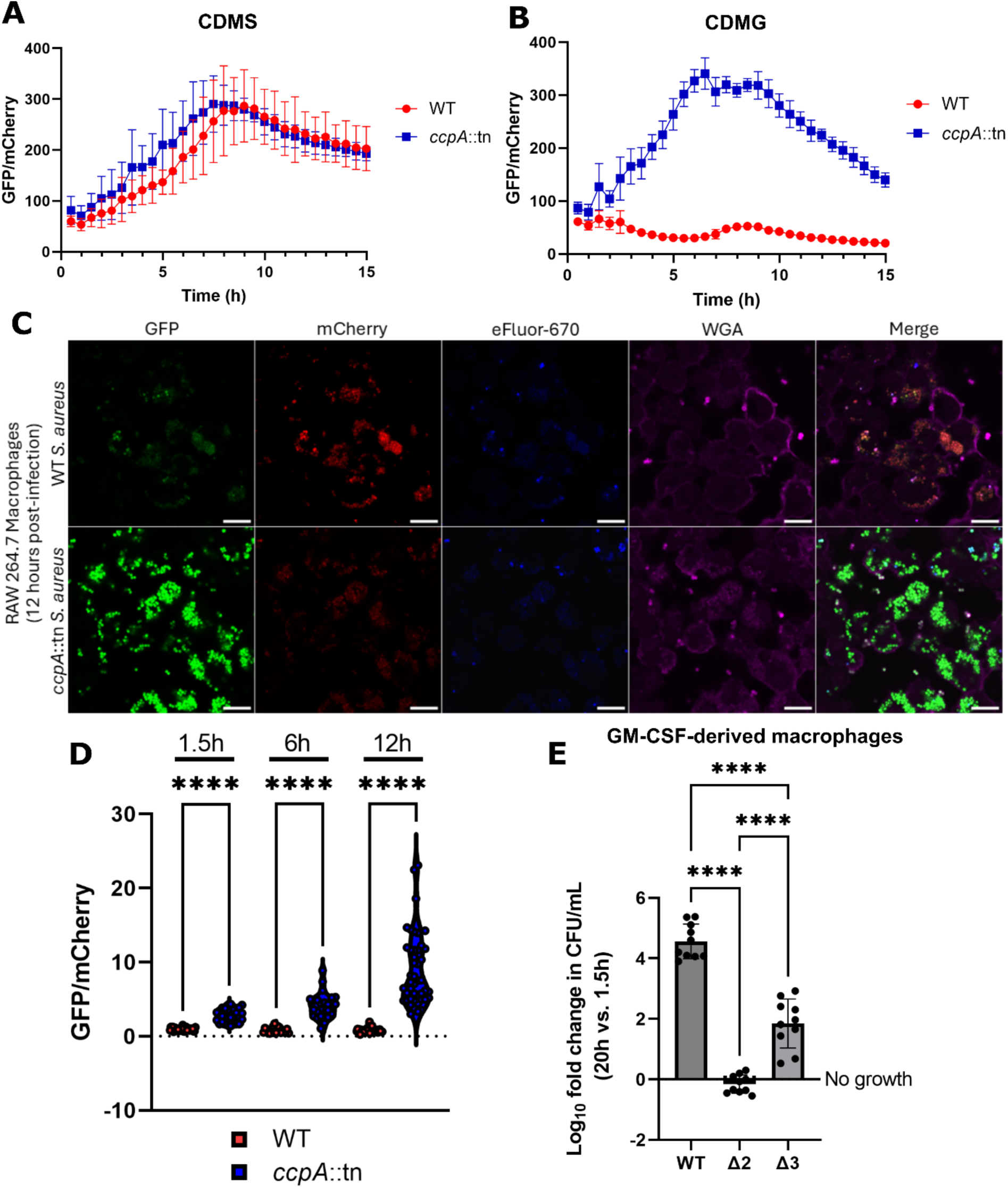
A CcpA-regulated GFP reporter shows that *S. aureus* experiences CCR within macrophages. In (**A**) and (**B**), the suppressive effect of glucose on GFP expression is shown. WT and *ccpA*::Tn *S. aureus* transformed with procD::GFP were grown overnight in tryptic soy broth (TSB) and diluted to an OD_600_ of 0.01. These strains were grown overnight in 200 µL of chemically defined medium with either succinate (CDM-S) or glucose (CDM-G) as the main carbon source. n = 3. OD_600_ and fluorescence readings were taken every 30 min. Data are plotted as a ratio of GFP/mCherry against time, ± S.D. (**C**) WT and *ccpA*::Tn *S. aureus* transformed with procD::GFP were grown overnight in TSB, combined with proliferation dye (eFluor-670nm), and used to infect RAW macrophages grown on glass coverslips, at a multiplicity of infection (MOI) of 30. At 1.5, 6, and 12 hpi, the plasmalemma of infected macrophages was stained with tetramethyl rhodamine isothiocyanate conjugated with wheat germ agglutinin (TMR-WGA). (Purple: TMR-WGA, Green: *S. aureus*, Blue: *S. aureus*, Red: *S. aureus*). mCherry was contrast-enhanced in ImageJ to allow easier visualization of bacteria. Scale bars are 10 µM. (**D**) Micrographs of RAW macrophages infected with USA 300 WT and a *ccpA* mutant (*ccpA*::Tn) transformed with procD::GFP were analyzed for fluorescence intensity in ImageJ. At each time point, the intensity of GFP and mCherry expression was measured. These background-corrected data are plotted as GFP/mCherry ± S.D. Samples sizes for these data were n = 30 for WT 1.5 h, n = 22 for *ccpA*::Tn 1.5 h, n = 34 for WT 6 h, n = 29 for *ccpA*::Tn 6 h, n = 26 for WT 12 h, and n = 45 for *ccpA*::Tn 12 h. Statistical significance was determined by a one-way ANOVA with Dunnett’s *post hoc* comparison. **** p ≤ 0.0001. (**E**) The indicated strains were grown overnight in TSB and then used to infect GM-CSF-derived human macrophages at a multiplicity of infection (MOI) of 5. Data are shown as mean Log_10_ fold change ± S.D. for the CFU/mL at 20 hpi relative to 1.5 hpi for each bacterial strain. These data derive from 10 biological replicate infections with macrophages derived from 3 independent donors. Statistical significance was determined by a one-way ANOVA with Tukey’s *post hoc* comparison. **** p ≤ 0.0001.

Macrophages adopt distinct activation states in which vesicular trafficking and glucose use differ [35–38]. Indeed, M1 macrophages express elevated levels of glucose transporters such as GLUT1, which could plausibly alter glucose availability within the phagosome [39]. Since all preceding experiments used M-CSF-differentiated macrophages, we asked whether macrophage activation state affects *S. aureus* growth in a proline-dependent manner. To address this, we infected M1-polarized macrophages with WT, Δ2, and Δ3 strains of *S. aureus*. Nevertheless, as in M-CSF-derived macrophages, WT and Δ3 strains of *S. aureus* were not restricted in M1-polarized macrophages, whereas the Δ2 strain failed to grow by 20 hpi (Fig. 8E). The restriction of bacterial growth for the Δ2 strain in these experiments allowed us to conclude that M1-polarized macrophages retain sufficient phagosomal glycolytic flux to impose CCR and repress proline biosynthesis during occupancy of the SaCP.

## Discussion

*S. aureus* is a globally significant pathogen that can infect virtually any tissue and cause disease across a wide range of severities [40]. The success of *S. aureus* is attributable in part to its ability to circumvent host immunity [41]. During infection, macrophages provide a first line of defence and clear bacteria by phagocytosis [42], internalizing cargo such as bacteria into membrane-bound phagosomes that mature into nutrient-depleted, microbicidal organelles [6,7,42,43]. Most phagocytosed bacteria are eradicated, but unlike non-pathogenic species, *S. aureus* survives within mature LAMP-1-positive phagolysosomes and can begin to replicate there [9]. The onset of *S. aureus* growth within a subset of macrophages occurs hours after infection and has been visualized both in cellular models and *in vivo* within liver resident Kupffer cells [9,44]. Growth in this niche requires that *S. aureus* acquire essential nutrients, including amino acids, from the host cell [13]. In this study, we investigated how *S. aureus* meets its requirement for proline and show that high-affinity proline transport is essential for *S. aureus* growth within primary human macrophages. We further show that, in cellular models of infection, *S. aureus* experiences CCR, which is likely to shape the metabolism of phagocytosed *S. aureus*.

Previous work has shown that *S. aureus* lacking ProT and PutP, the two high-affinity proline transporters, is significantly attenuated in a systemic model of murine infection [14]. This attenuation may arise, at least in part, from a failure of the bacteria to replicate within and escape from Kupffer cells. During systemic infection, Kupffer cells represent a critical bottleneck for *S. aureus,* as ∼90% of the bacteria are phagocytosed by these cells, which express the phagocytic receptor CRIg and capture bacteria from the blood [44,45]. Subsets of WT *S. aureus* eventually grow within Kupffer cells and disseminate to other niches within the body [44]. Our data using cell culture models of infection demonstrate that *proT-* and *putP-*deficient *S. aureus* fails to replicate within macrophages after phagocytosis; this would be expected to limit bacterial dissemination during systemic infection and could be the underlying cause of the previously published observations [14].

Following maturation, the SaCP becomes a degradative, acidic compartment in which the bacteria can begin to proliferate [9]. The phagosome is expected to be nutrient-depleted, in part through host nutrient sequestration mechanisms that collectively constitute nutritional immunity [28]. The capacity of *S. aureus* to overcome nutritional immunity in this niche is therefore central to its proliferative capacity. Amino acid acquisition is particularly important for *S. aureus* because proline serves as a carbon source and an osmolyte, as well as a substrate for protein synthesis [14]. Transcriptomic analysis of chronic *S. aureus* infections identified significant increases in PutP, underscoring the importance of proline to *S. aureus* pathogenesis [46]. These data, along with the activity of the amino acid transporter SLC36A1, a lysosomal transporter that effluxes proline from the phagosome lumen into the cytosol, support the view that the phagosome is proline-depleted [29]. Beyond proline, *S. aureus* also requires the high-affinity branched-chain amino acid (BCAA) transporter BrnQ1 for growth within macrophages, indicating that phagosomal BCAA availability is likewise low [13]. Together, these observations indicate that the SaCP is an amino acid-depleted niche in which *S. aureus* depends on high-affinity amino acid transporters for growth.

Our findings demonstrate that high-affinity proline transport is required for *S. aureus* replication within macrophages (Fig. 3B and C). That the Δ2 strain fails to replicate within macrophages suggests that, *in cellulo*, phagosomal proline is too scarce for the low-affinity and minor transporters ProP and OpuC and OpuD (Fig. 1) to compensate for the loss of ProT and PutP. Consistent with this, the *K_m_* of the high-affinity transporters is ∼4 μM, whereas that of the low-affinity transporters is ∼350 μM, well above the 174 μM proline present in RPMI [14,34,47]. The lysosomal proline concentration has been estimated at ∼212 μM, below the concentration required for maximal low-affinity proline transport [48]. Taking proline efflux into account, phagosomal proline is therefore likely to be sufficient to support growth through high-affinity uptake but is insufficient to support growth through low-affinity uptake [34,47,49], a hypothesis supported by our data. Macrophages constitutively pinocytose and deliver extracellular nutrients to the SaCP [33]. Ongoing pinocytosis could therefore deliver extracellular proline to the SaCP and raise intraphagosomal proline to levels that support growth through low-affinity transport. Consistent with this, proline exogenously supplied to the tissue culture medium rescued the growth of *putP- and proT*-deficient *S. aureus* inside macrophages (Fig. 4B and C). The proline concentration of the SaCP *in vivo* is not known, but conditions that alter proline abundance would be expected to either support or restrict bacterial growth.

Phagosomes mature into degradative compartments in which proteolysis occurs [50]. Protein degradation within this niche could therefore serve as a source of proline for *S. aureus*, because *S. aureus* has dedicated oligopeptide transporters capable of importing proline-containing peptides [16]. Within the phagosome, these transporters could allow *S. aureus* to import proline-containing di- and tripeptides to support intracellular growth. Although Δ2 and Δ4 strains of *S. aureus* can use peptide-derived proline for growth *in vitro* (e.g., with tryptone), their growth defects within macrophages indicate that intraphagosomal proline-containing peptides are too scarce to support growth (Fig. 6B and C). Proline restriction in the phagosome lumen presumably arises from active efflux by host amino acid transporters such as SLC36A1 [29]. Peptides may likewise be effluxed across the SaCP membrane into the cytosol by SLC15A3 and SLC15A4 [27]. Although these peptide transporters have been characterized only on endosomal compartments, they may be retained on the SaCP following phagosome-lysosome fusion [29,50]. In addition, eructophagy, the expulsion of internalized particulates back into the extracellular environment [51], could further limit the nutrient pool within the SaCP. Through such mechanisms, phagocytosed bacteria such as *S. aureus* may be denied access to nutrients, including proline and proline-containing peptides, released by macromolecule degradation within macrophages.

Macrophages are best known for their microbicidal functions, but they also undergo autophagy [52]. Autophagy maintains cellular homeostasis by degrading intracellular organelles and proteins, repurposing macromolecules during nutrient deprivation [53]. When nutrients are scarce, cells sequester organelles within autophagosomes that fuse with lysosomes, allowing degradation [54]. Autophagy may therefore cause the intracellular amino acid pool to fluctuate, providing a resource for the host and possibly for *S. aureus*. Notably, intracellular *S. aureus* manipulates macrophage central carbon metabolism to induce autophagy-associated responses [55]. This suggests that *S. aureus* modulates host metabolism to improve intracellular nutrient acquisition. Autophagy-driven degradation of host proteins could make proline available to *S. aureus* within some SaCPs, permitting growth. A comparable mechanism operates in *Francisella tularensis,* an intracellular pathogen that induces macrophage autophagy and uses amino acids from degraded proteins as a carbon source for replication [56]. Modulating autophagy may be a common nutrient-scavenging strategy among intracellular bacteria: *Coxiella burnetii,* an obligate intracellular pathogen, uses type IV secreted effectors to recruit macrophage autophagosomes to its vacuole for nutrient acquisition [57]. Whether autophagy-related processes modulate *S. aureus* growth by altering nutrient availability remains unclear.

The presence of glucose transporters in the phagosomal membrane has led to the expectation that the phagosome is glucose-depleted [30,31,58]. The reliance of other intracellular pathogens, such as *Histoplasma capsulatum* and *Mycobacterium tuberculosis,* on glucose-independent metabolic pathways for proliferation within phagosomes has been taken to support this view [59,60]. Here, by contrast, we find that, *in cellulo*, the Δ2 *S. aureus* strain lacking the two high-affinity proline transporters experiences CCR, which limits proline biosynthesis and produces a proline-dependent growth defect within macrophages. It follows that *S. aureus* must metabolize glucose within the phagosome. To test this, we built a fluorescent reporter in which a CcpA-regulated promoter drives GFP, with constitutive mCherry to visualize the bacteria [15]. Using this reporter, we found that WT *S. aureus* expresses significantly less GFP than a *ccpA* mutant within phagosomes, indicating that, under the conditions used here, phagosomal glucose is sufficient to induce CCR (Fig. 8). Because CCR is triggered by FBP, a glycolytic intermediate, *S. aureus* must be metabolizing glucose in this niche, at least over the course of our experiments [15]. Ongoing pinocytosis may deliver this glucose to the SaCP; metabolites including valine, leucine, and inosine monophosphate, as well as proline (this study), are known to reach this compartment [13,33]. Whatever the route of delivery, our findings establish that glycolytic flux is occurring in the SaCP, enough to engender CCR on the compartmentalized *S. aureus*.

Beyond fluid-phase uptake, differential trafficking or activity of host glucose transporters such as GLUT1 could also modulate glucose availability within the phagosome [39,61–63] GLUT1 is central to the microbicidal functions of inflammatory macrophages and is strongly upregulated upon M1 polarization, raising the possibility that it is delivered to the SaCP [39]. Despite this, M1 polarization did not alter the growth of Δ2 *S. aureus*, which still experienced CCR (Fig. 8E).

Proline acquisition is critical to *S. aureus* physiology and to its ability to cause disease [14]. Consistent with this, clinical isolates of *S. aureus* do not carry loss-of-function mutations in *putP* or *proT*, and both genes are fully conserved [14,20]. The importance of proline to *S. aureus* growth is evident here: in the absence of both ProT and PutP, *S. aureus* is severely impaired for growth in macrophages (Fig. 3B and C). This dependence on ProT and PutP is, however, sensitive to the proline concentration of the surrounding environment (Fig. 4). Inherited disorders of proline metabolism, collectively termed hyperprolinemia, raise plasma proline well above the concentrations used here [64]. Affected individuals can have plasma proline concentrations of ∼2.9 mM, a level that in our experiments was sufficient to rescue growth of Δ4 *S. aureus* bacteria [65]. Host proline availability may therefore vary enough under some physiological conditions to supply *S. aureus* with the proline it requires during infection.

Taken together, our data reveal that the SaCP is proline-depleted and that *S. aureus* requires high-affinity proline transport through ProT or PutP to grow within this intracellular compartment. In this same niche, we demonstrate that there exists sufficient glycolytic flux to impose CcpA-dependent repression on the bacteria, and thus repression of de novo proline biosynthesis, despite the bacteria being starved for this amino acid. By defining how *S. aureus* exploits the intracellular niche to acquire essential nutrients, this work points to therapeutic targets that could help eradicate persistent intracellular reservoirs of *S. aureus*.

## Materials and Methods

### Bacterial strains, plasmids, growth media, and culture conditions

The bacterial strains and plasmids used in this study are listed in **Tables S1 and S2.** All liquid cultures were grown overnight, aerobically, at 37°C with shaking at 250 rpm. *S. aureus* strains were grown in tryptic soy broth (TSB), on TSB solidified with 1.5% (w/v) agar (TSA), or in complete chemically defined medium (CDM), as previously described [66]. Nutrient concentrations were varied in some experiments, as indicated. Where appropriate, media were supplemented with antibiotics at the following concentrations: 10 µg/mL chloramphenicol, 3 µg/mL erythromycin, 20 µg/mL lincomycin, and 4 µg/mL tetracycline. *E. coli* was grown in Luria-Bertani broth (LB) or on LB solidified with 1.5% (w/v) agar (LBA), with 100 µg/mL ampicillin for plasmid maintenance.

### Construction of bacterial strains and plasmids

All strains **(Table S1)**, plasmids **(Table S2)**, and oligonucleotides **(Table S3)** used in this study are listed in the supplemental material. Transposon insertion mutants (*proT*::Ery*, ccpA*::Ery, and *proC*::Ery) **(Table S1)** were obtained from the Nebraska Transposon Mutant Library (NTML) and confirmed by colony PCR using the appropriate primers **(Table S3)**. To combine mutations in a single strain (i.e., Δ3 and Δ4), resistance cassettes in NTML strains were removed or replaced with alternative cassettes, yielding *proC*::Tn and *ccpA*::Tet (hereafter *ccpA*::Tn), using pTNT and pTET, respectively, as previously described [67]. We confirmed cassette replacement by resistance phenotype and colony PCR using the appropriate primers **(Table S3)**. The re-marked mutations were mobilized by phage transduction to generate Δ3 and Δ4. We prepared phage lysates from the re-marked NTML strains using phage 80α and standard techniques. Recipient strains were transduced and plated on TSA supplemented with the appropriate antibiotics and 10 mM citrate, and transductants were confirmed by colony PCR using the appropriate primers **(Table S3).**

Vectors used in this study are summarized in **Table S2**; plasmids generated for this study were created using restriction enzyme-based cloning techniques and verified by DNA sequencing. To create the plasmid procD::GFP, where GFP expression was subject to CcpA regulation, the *rocD* promoter was amplified from *S. aureus* USA300 genomic DNA and digested with EcoRI and KpnI. This digest product was cloned upstream of the promoter-less GFP in pCN56, creating pSG1. Next, a SarA-promoter-mCherry fusion was amplified from the pAH9 vector, digested with XhoI, and cloned into pSG1, creating procD::GFP. This vector was then transformed into chemically competent *E. coli* DH5α and plated on LBA with 100 µg/ml ampicillin. *E. coli* DH5α carrying procD::GFP was identified by colony PCR, and the isolated plasmid was confirmed by restriction digest and DNA sequencing. The vector was then electroporated into *S. aureus* RN4220 and subsequently electroporated into *S. aureus* USA300 and the *ccpA*::Tn mutant.

### *In vitro* growth analyses

To assess *in vitro* growth defects in *S. aureus* mutant strains, bacteria were grown overnight in TSB with antibiotics at 37°C, pelleted, washed with sterile saline (0.9% w/v NaCl), and subcultured in serum-free (SF) RPMI 1640 (Wisent), SF-RPMI supplemented with 340 µM, 680 µM, 1.3 mM, or 2.6 mM proline, or SF-RPMI with 0.1% (w/v) tryptone. Bacteria were also subcultured in CDM with and without glucose, proline, or succinate (2.77 mM). Cultures were started at an OD_600_ of 0.01, and the final endpoint OD_600_ was measured after 24 h at 37°C with shaking at 250 rpm. For each experiment, bacteria were cultured in a 2 mL volume in 13 mL polypropylene snap-cap tubes.

To determine the impact of glucose on GFP expression from procD::GFP, WT *S. aureus* USA300 and *ccpA*::Tn carrying procD::GFP were grown overnight in TSB and diluted to an OD_600_ of 0.01 in a 200 μL volume of CDM with either succinate (CDM-S, 2.77 mM) or glucose (CDM-G, 2.77 mM) as the main carbon source, in a 96-well plate [66]. The 96-well plate was incubated for 24 h at 37°C with shaking (Agilent BioTek Cytation). OD_600_ and fluorescence readings were taken every 30 min, and background-corrected GFP/mCherry was graphed over time.

### Isolation and differentiation of primary human macrophages from human peripheral blood

Primary human macrophages were derived from peripheral blood mononuclear cells (PBMCs) isolated from whole blood taken from healthy volunteers, in accordance with protocols approved by the University of Western Ontario’s Research Ethics Board. Mononuclear cell fractions were isolated by gradient centrifugation using Lympholyte-Poly according to the manufacturer’s instructions. Monocytes were purified from these fractions and cultured, as previously described, in RPMI supplemented with 10% (v/v) fetal bovine serum (FBS), antibiotic/antimycotic solution, and recombinant human M-CSF at 10 ng/mL or GM-CSF at 20 ng/mL [9]. After 5 days of differentiation, adherent cells were washed with sterile PBS, and the medium was replaced with fresh RPMI containing 10% FBS and M-CSF or GM-CSF, together with 250 ng/mL LPS and 10 ng/mL IFNγ, and without antibiotic/antimycotic solution, as previously described [68]. Macrophages were differentiated until day 7 and used experimentally until day 10.

### Macrophage infection assay and enumeration of gentamicin-protected bacteria

For standard infections, RAW 264.7 and primary human M-CSF-derived macrophages were maintained in RPMI with 5% (v/v) FBS at 37°C and 5% CO_2_. Twenty-four hours before infection, RAW 264.7 cells were seeded in 12-well plates at 90% confluence, giving 1.8 x 10^6^ cells per well. Bacterial strains were grown overnight and normalized to an OD_600_ of 0.5. Macrophages were infected in SF-RPMI at a multiplicity of infection (MOI) of 2 to 5. Bacteria were synchronized onto the monolayer by centrifugation at 277 x g for 2 min, and phagocytosis proceeded for 30 min. The medium was then replaced with SF-RPMI containing 100 µg/mL gentamicin for 1 h to kill extracellular bacteria, after which the macrophages were washed twice with sterile PBS and half of the wells were lysed with 0.1% (v/v) Triton X-100 at the 1.5 h time point. The remaining wells were incubated under the conditions described above, or in SF-RPMI supplemented with proline (340 μM, 680 μM) or 5% (v/v) FBS until 20 hpi, at which point the supernatant was collected and centrifuged to pellet any bacteria that had grown out of the macrophages. These wells were then lysed with 0.5 mL of 0.1% (v/v) Triton X-100, and the lysate was combined with the pellet to capture total bacterial growth. Both 1.5 h and 20 h lysates were serially diluted to 10^5^ with sterile saline (0.9% w/v NaCl) and drop-plated onto TSA for CFU determination. To calculate the log_10_ fold change, the CFU/mL at 20 h was divided by the CFU/mL at 1.5 h, and the resulting ratio was log_10_-transformed and plotted for each biological replicate of each strain.

### Intracellular proliferation assay

Replicating bacteria within macrophage phagosomes were visualized using a fluorescence-based proliferation assay [32]. Briefly, GFP-positive *S. aureus* was grown overnight and labelled with eFluor-670 proliferation dye. Macrophages seeded onto glass coverslips were infected with these bacteria at an MOI of 30. Bacteria were synchronized onto the monolayer by centrifugation at 277 x g for 2 min, and phagocytosis proceeded for 30 min. The medium was then replaced with SF-RPMI containing 100 µg/mL gentamicin for 1 h to kill extracellular bacteria. Coverslips were removed at 1.5, 6, 12, and 20 hpi. Those removed at 20 h were stained with 1 µg/mL tetramethylrhodamine-conjugated wheat germ agglutinin (TMR-WGA, Thermo Fisher Scientific, Cat. No. W849) and fixed with 4% (v/v) paraformaldehyde (PFA) for 20 min. Coverslips removed at 1.5, 6, and 12 hpi were fixed with 4% (v/v) PFA and then permeabilized with pre-chilled 100% methanol at -20°C for 5 min for LAMP-1 immunostaining. Permeabilized coverslips were blocked with undiluted human plasma, which contains sufficient IgG to block protein A on *S. aureus*. Coverslips were then incubated with a mouse anti-human LAMP-1 antibody (clone H4A3, Developmental Studies Hybridoma Bank), followed by a Cy3-conjugated goat anti-mouse secondary antibody (Jackson ImmunoResearch). Coverslips were mounted on microscope slides using ProLong™ Diamond Antifade Mountant (Thermo Fisher Scientific) and imaged by confocal microscopy using a Zeiss LSM 880.

To quantify GFP and mCherry fluorescence in images of *S. aureus* carrying procD::GFP, fluorescence intensities were measured with the ROI tool in ImageJ and background subtracted. All images were acquired using identical acquisition settings.

### Statistical analysis

All data were analyzed and graphed in GraphPad Prism. Statistical significance was determined using Mann-Whitney, one-way ANOVA, and two-way ANOVA, as indicated in the figure legends. Tukey’s, Dunnett’s, Dunn’s, and Šídák’s *post hoc* comparisons were used where appropriate.

## Ethics statement

Whole blood was drawn from healthy adult volunteers after obtaining signed consent in accordance with protocols approved by the University of Western Ontario’s Research Ethics Board.

## Acknowledgments

We thank members of the Heinrichs laboratory for helpful discussions and advice throughout this study. This research was supported by Canadian Institutes of Health Research grant PJT-183848 (D.E.H.).

## Author contributions

SG, RSF, and DEH designed the research; SG and RSF performed the experiments; all authors analyzed the data and contributed to writing and editing the manuscript.

## Conflict of interest

The authors declare no competing interests.

---

**Table S1.** *S. aureus* strains used in this study.

| **Strain** | **Description** | **Source** |
|---|---|---|
| ***S. aureus*** |  |  |
| USA300 | Resistance plasmid-cured CA-MRSA | Lab stock |
| RN4220 | Restriction-deficient*,* capable of accepting foreign DNA | Lab stock |
| USA300 with pCG44 | Plasmid-cured CA-MRSA carrying pCG44 | This study |
| USA300 Δ*putP* | USA300 WT with *putP* deletion | Lab stock |
| JE2 NE71 | JE2 containing *bursa aurealis* transposon insertion in *proT* | NTML |
| JE2 NE1670 | JE2 containing *bursa aurealis* transposon insertion in *ccpA* | NTML |
| JE2 NE520 | JE2 containing *bursa aurealis* transposon insertion in *proC* | NTML |
| USA300 *proT*::Tn | WT USA300 containing *bursa aurealis* transposon insertion in *proT,* marked with ery<sup>R</sup> | This study |
| USA300 *ccpA*::Tn | WT USA300 containing *bursa aurealis* transposon insertion in *ccpA,* marked with tet<sup>R</sup> | This study |
| USA300 *proC*::Tn | WT USA300 containing *bursa aurealis* transposon insertion in *proC,* unmarked | This study |
| USA300 with procD::GFP | WT USA300 carrying pProcD::GFP | This study |
| USA300 *ccpA*::Tn with procD::GFP | WT USA300 with NTML transposon insertion in *ccpA*, marked with tet<sup>R</sup>, carrying pProcD::GFP | This study |
| Δ2 | WT USA300 with deletion in *putP* and NTML transposon insertion in *proT* | This study |
| Δ2 with pCG44 | WT USA300 with deletion in *putP* and NTML transposon insertion in *proT*, with pCG44 | This study |
| Δ3 | WT USA300 with deletion in *putP* and NTML transposon insertion in *proT* and *ccpA* | This study |
| Δ3 with pCG44 | WT USA300 with deletion in *putP* and NTML transposon insertion in *proT* and *ccpA*, with pCG44 | This study |
| Δ4 | WT USA300 with deletion in *putP* and NTML transposon insertionin *proT, ccpA, proC* | This study |
| Δ4 with pCG44 | WT USA300 with deletion in *putP* and NTML transposon insertion in *proT, ccpA, proC,* with pCG44 | This study |
| ***E. coli*** |  |  |
| DH5-α | Cloning strain | Lab stock |

**Table S2.** Plasmids used in this study.

| **Name** | **Description** | **Source** |
|---|---|---|
| pTET | A modified, temperature-sensitive plasmid to allow for the replacement of Ery<sup>R</sup> cassette in NTML mutants with a tetracycline resistance cassette; Cm<sup>R</sup>; Tet<sup>R</sup> | NTML |
| pTNT | A modified, temperature-sensitive plasmid to allow for the deletion of resistance cassettes in NTML mutants, while retaining the transposon; Cm<sup>R</sup> | NTML |
| pCG44 | A constitutive pHluorin expression vector used to visualize intracellular *S. aureus* by fluorescent protein expression; Cm<sup>R</sup> | Lab stock |
| pProcD::GFP | A pCN56-derived vector with the *rocD* promoter fused to GFP and the *sarA* promoter fused to mCherry; Ery<sup>R</sup> | This study |

All plasmids contain Amp<sup>R</sup> for plasmid maintenance in *E. coli.* Antibiotic resistance abbreviations: Amp<sup>R</sup>: Ampicillin; Cm<sup>R</sup>: Chloramphenicol; Ery<sup>R</sup>: Erythromycin; Tet<sup>R</sup>: Tetracycline

**Table S3.**
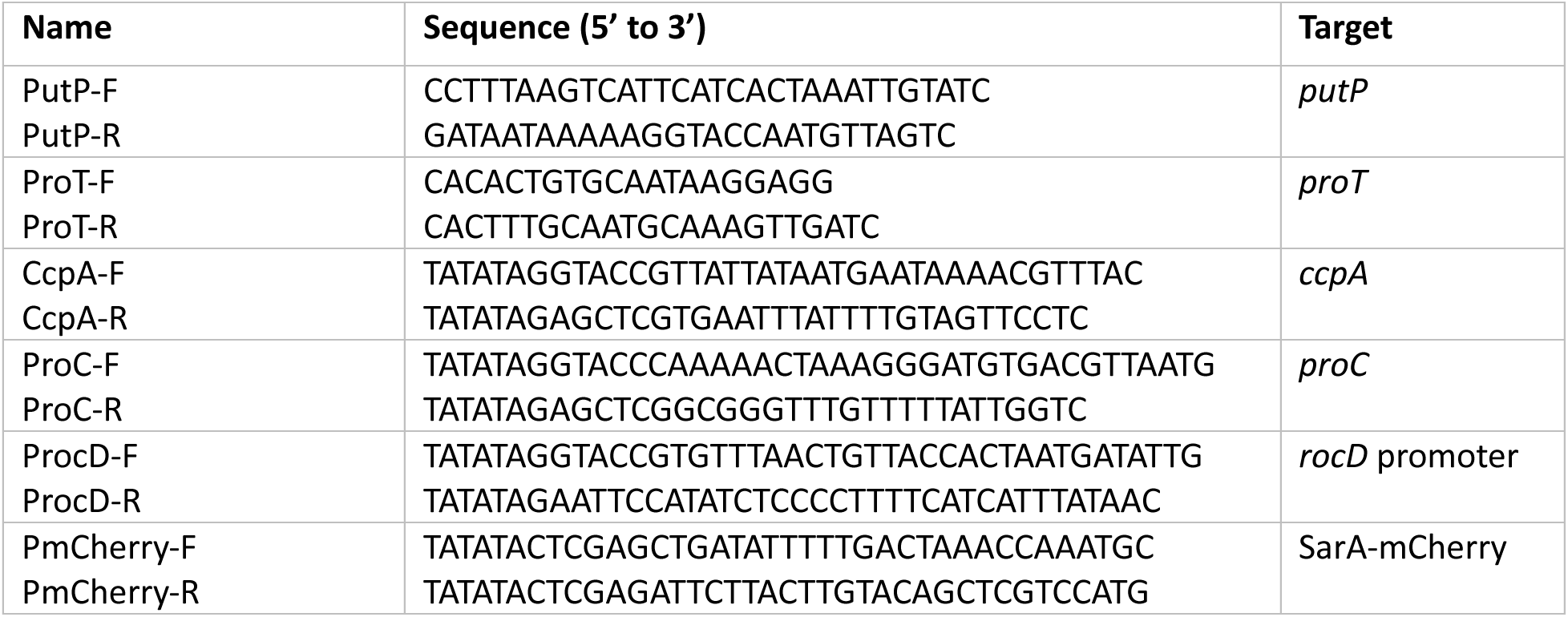
Primers used in this study.

## Notes

### Competing Interest Statement

The authors have declared no competing interest.

## References

1. Silva-Santana G. *Staphylococcus aureus*: Dynamics of pathogenicity and antimicrobial-resistance in hospital and community environments - Comprehensive overview. Research in Microbiology. 2025;176: 104267. doi:10.1016/j.resmic.2025.104267

2. Piewngam P, Otto M. *Staphylococcus aureus* colonization and strategies for decolonization. Lancet Microbe. 2024;5: e606–e618. doi:10.1016/S2666-5247(24)00040-5

3. Touaitia R, Mairi A, Ibrahim NA, Basher NS, Idres T, Touati A. *Staphylococcus aureus*: A Review of the Pathogenesis and Virulence Mechanisms. Antibiotics. 2025;14: 470. doi:10.3390/antibiotics14050470

4. IHME Pathogen Core Group. Global burden associated with 85 pathogens in 2019: a systematic analysis for the Global Burden of Disease Study 2019. Lancet Infect Dis. 2024;24: 868–895. doi:10.1016/S1473-3099(24)00158-0

5. Cheung GYC, Bae JS, Otto M. Pathogenicity and virulence of *Staphylococcus aureus*. Virulence. 12: 547–569. doi:10.1080/21505594.2021.1878688

6. Flannagan RS, Heit B, Heinrichs DE. Antimicrobial Mechanisms of Macrophages and the Immune Evasion Strategies of *Staphylococcus aureus*. Pathogens. 2015;4: 826–868. doi:10.3390/pathogens4040826

7. Flannagan RS, Jaumouillé V, Grinstein S. The Cell Biology of Phagocytosis. Annual Review of Pathology: Mechanisms of Disease. 2012;7: 61–98. doi:10.1146/annurev-pathol-011811-132445

8. Rodrigues Lopes I, Alcantara LM, Silva RJ, Josse J, Vega EP, Cabrerizo AM, et al. Microscopy-based phenotypic profiling of infection by *Staphylococcus aureus* clinical isolates reveals intracellular lifestyle as a prevalent feature. Nat Commun. 2022;13: 7174. doi:10.1038/s41467-022-34790-9

9. Flannagan RS, Heit B, Heinrichs DE. Intracellular replication of *Staphylococcus aureus* in mature phagolysosomes in macrophages precedes host cell death, and bacterial escape and dissemination. Cellular Microbiology. 2016;18: 514–535. doi:10.1111/cmi.12527

10. Surewaard BGJ, Deniset JF, Zemp FJ, Amrein M, Otto M, Conly J, et al. Identification and treatment of the *Staphylococcus aureus* reservoir in vivo. J Exp Med. 2016;213: 1141–1151. doi:10.1084/jem.20160334

11. Bertrand BP, Shinde D, Thomas VC, Whiteley M, Ibberson CB, Kielian T. Metabolic diversity of human macrophages: potential influence on *Staphylococcus aureus* intracellular survival. Infection and Immunity. 2024;92: e00474–23. doi:10.1128/iai.00474-23

12. Flannagan RS, Kuiack RC, McGavin MJ, Heinrichs DE. *Staphylococcus aureus* Uses the GraXRS Regulatory System To Sense and Adapt to the Acidified Phagolysosome in Macrophages. mBio. 2018;9: 10.1128/mbio.01143-18. doi:10.1128/mbio.01143-18

13. Moldovan A, Flannagan RS, Rühling M, Stelzner K, Hans C, Paprotka K, et al. Inactivation of branched-chain amino acid uptake halts *Staphylococcus aureus* growth and induces bacterial quiescence within macrophages. PLoS Pathog. 2025;21: e1013291. doi:10.1371/journal.ppat.1013291

14. Lehman MK, Sturd NA, Razvi F, Wellems DL, Carson SD, Fey PD. Proline transporters ProT and PutP are required for *Staphylococcus aureus* infection. PLoS Pathog. 2023;19: e1011098. doi:10.1371/journal.ppat.1011098

15. Li C, Sun F, Cho H, Yelavarthi V, Sohn C, He C, et al. CcpA Mediates Proline Auxotrophy and Is Required for *Staphylococcus aureus* Pathogenesis. J Bacteriol. 2010;192: 3883–3892. doi:10.1128/JB.00237-10

16. Lehman MK, Nuxoll AS, Yamada KJ, Kielian T, Carson SD, Fey PD. Protease-Mediated Growth of *Staphylococcus aureus* on Host Proteins Is opp3 Dependent. mBio. 2019;10: 10.1128/mbio.02553-18. doi:10.1128/mbio.02553-18

17. Bae JH, Miller KJ. Identification of two proline transport systems in *Staphylococcus aureus* and their possible roles in osmoregulation. Appl Environ Microbiol. 1992;58: 471–475. doi:10.1128/aem.58.2.471-475.1992

18. Wengender PA, Miller KJ. Identification of a PutP proline permease gene homolog from *Staphylococcus aureus* by expression cloning of the high-affinity proline transport system in Escherichia coli. Appl Environ Microbiol. 1995;61: 252–259. doi:10.1128/aem.61.1.252-259.1995

19. Bayer AS, Coulter SN, Stover CK, Schwan WR. Impact of the high-affinity proline permease gene (putP) on the virulence of *Staphylococcus aureus* in experimental endocarditis. Infect Immun. 1999;67: 740–744. doi:10.1128/IAI.67.2.740-744.1999

20. Schwan WR, Coulter SN, Ng EYW, Langhorne MH, Ritchie HD, Brody LL, et al. Identification and Characterization of the PutP Proline Permease That Contributes to In Vivo Survival of *Staphylococcus aureus* in Animal Models. Infect Immun. 1998;66: 567–572. doi:10.1128/iai.66.2.567-572.1998

21. Wetzel KJ, Bjorge D, Schwan WR. Mutational and transcriptional analyses of the *Staphylococcus aureus* low-affinity proline transporter OpuD during in vitro growth and infection of murine tissues. FEMS Immunol Med Microbiol. 2012;64: 292–293. doi:10.1111/j.1574-695X.2011.00880.x

22. Schwan WR, Lehmann L, McCormick J. Transcriptional activation of the *Staphylococcus aureus* putP gene by low-proline-high osmotic conditions and during infection of murine and human tissues. Infect Immun. 2006;74: 399–409. doi:10.1128/IAI.74.1.399-409.2006

23. Schuster CF, Bellows LE, Tosi T, Campeotto I, Corrigan RM, Freemont P, et al. The second messenger c-di-AMP inhibits the osmolyte uptake system OpuC in *Staphylococcus aureus*. Sci Signal. 2016;9: ra81. doi:10.1126/scisignal.aaf7279

24. Zeden MS, Schuster CF, Bowman L, Zhong Q, Williams HD, Gründling A. Cyclic di-adenosine monophosphate (c-di-AMP) is required for osmotic regulation in *Staphylococcus aureus* but dispensable for viability in anaerobic conditions. J Biol Chem. 2018;293: 3180–3200. doi:10.1074/jbc.M117.818716

25. Schwan WR, Wetzel KJ. Osmolyte transport in *Staphylococcus aureus* and the role in pathogenesis. World J Clin Infect Dis. 2016;6: 22–27. doi:10.5495/wjcid.v6.i2.22

26. Zhang Z, Kasai S, Sakaniwa K, Fujimura A, Ohto U, Shimizu T. The structures of the peptide transporters SLC15A3 and SLC15A4 reveal the recognition mechanisms for substrate and TASL. Structure. 2025;33: 330–337.e4. doi:10.1016/j.str.2024.11.019

27. Nakamura N, Lill JR, Phung Q, Jiang Z, Bakalarski C, de Mazière A, et al. Endosomes are specialized platforms for bacterial sensing and NOD2 signalling. Nature. 2014;509: 240–244. doi:10.1038/nature13133

28. Mylvaganam S, Freeman SA. The resolution of phagosomes. Immunological Reviews. 2023;319: 45–64. doi:10.1111/imr.13260

29. Sagné C, Agulhon C, Ravassard P, Darmon M, Hamon M, El Mestikawy S, et al. Identification and characterization of a lysosomal transporter for small neutral amino acids. Proc Natl Acad Sci U S A. 2001;98: 7206–7211. doi:10.1073/pnas.121183498

30. Schmidt S, Joost HG, Schürmann A (2009) GLUT8, the enigmatic intracellular hexose transporter. Am J Physiol Endocrinol Metab 296(4): E614–E618. 10.1152/ajpendo.91019.2008

31. Rong Y, McPhee CK, Deng S, Huang L, Chen L, Liu M, et al. Spinster is required for autophagic lysosome reformation and mTOR reactivation following starvation. Proc Natl Acad Sci U S A. 2011;108: 7826–7831. doi:10.1073/pnas.1013800108

32. Flannagan RS, Heinrichs DE. A Fluorescence Based-Proliferation Assay for the Identification of Replicating Bacteria Within Host Cells. Front Microbiol. 2018;9: 3084. doi:10.3389/fmicb.2018.03084

33. Flannagan RS, Heinrichs DE. Macrophage-driven nutrient delivery to phagosomal *Staphylococcus aureus* supports bacterial growth. EMBO Rep. 2020;21: e50348. doi:10.15252/embr.202050348

34. Townsend DE, Wilkinson BJ. Proline transport in *Staphylococcus aureus*: a high-affinity system and a low-affinity system involved in osmoregulation. J Bacteriol. 1992;174: 2702–2710. doi:10.1128/jb.174.8.2702-2710.1992

35. Blagih J, Jones RG. Polarizing Macrophages through Reprogramming of Glucose Metabolism. Cell Metabolism. 2012;15: 793–795. doi:10.1016/j.cmet.2012.05.008

36. Ji Y, Li X, Yao X, Sun J, Yi J, Shen Y, et al. Macrophage polarization: molecular mechanisms, disease implications, and targeted therapeutic strategies. Front Immunol. 16: 1732718. doi:10.3389/fimmu.2025.1732718

37. Lee KMC, Achuthan AA, Hamilton JA. GM-CSF: A Promising Target in Inflammation and Autoimmunity. Immunotargets Ther. 2020;9: 225–240. doi:10.2147/ITT.S262566

38. Cho H, Kwon H-Y, Sharma A, Lee SH, Liu X, Miyamoto N, et al. Visualizing inflammation with an M1 macrophage selective probe via GLUT1 as the gating target. Nat Commun. 2022;13: 5974. doi:10.1038/s41467-022-33526-z

39. Freemerman AJ, Johnson AR, Sacks GN, Milner JJ, Kirk EL, Troester MA, et al. Metabolic Reprogramming of Macrophages. J Biol Chem. 2014;289: 7884–7896. doi:10.1074/jbc.M113.522037

40. Tong SYC, Davis JS, Eichenberger E, Holland TL, Fowler VG. *Staphylococcus aureus* infections: epidemiology, pathophysiology, clinical manifestations, and management. Clin Microbiol Rev. 2015;28: 603–661. doi:10.1128/CMR.00134-14

41. de Jong NWM, van Kessel KPM, van Strijp JAG. Immune Evasion by *Staphylococcus aureus*. Microbiology Spectrum. 2019;7: 10.1128/microbiolspec.gpp3-0061–2019. doi:10.1128/microbiolspec.gpp3-0061-2019

42. Pidwill GR, Gibson JF, Cole J, Renshaw SA, Foster SJ. The Role of Macrophages in *Staphylococcus aureus* Infection. Front Immunol. 2021;11: 620339. doi:10.3389/fimmu.2020.620339

43. Flannagan RS, Cosío G, Grinstein S. Antimicrobial mechanisms of phagocytes and bacterial evasion strategies. Nat Rev Microbiol. 2009;7: 355–366. doi:10.1038/nrmicro2128

44. Surewaard BGJ, Deniset JF, Zemp FJ, Amrein M, Otto M, Conly J, et al. Identification and treatment of the *Staphylococcus aureus* reservoir in vivo. J Exp Med. 2016;213: 1141–1151. doi:10.1084/jem.20160334

45. Zeng Z, Surewaard BGJ, Wong CHY, Geoghegan JA, Jenne CN, Kubes P. CRIg Functions as a Macrophage Pattern Recognition Receptor to Directly Bind and Capture Blood-Borne Gram-Positive Bacteria. Cell Host & Microbe. 2016;20: 99–106. doi:10.1016/j.chom.2016.06.002

46. Urso A, Monk IR, Cheng Y-T, Predella C, Wong Fok Lung T, Theiller EM, et al. *Staphylococcus aureus* adapts to exploit collagen-derived proline during chronic infection. Nat Microbiol. 2024;9: 2506–2521. doi:10.1038/s41564-024-01769-9

47. Bae JH, Miller KJ. Identification of two proline transport systems in *Staphylococcus aureus* and their possible roles in osmoregulation. Appl Environ Microbiol. 1992;58: 471–475. doi:10.1128/aem.58.2.471-475.1992

48. Abu-Remaileh M, Wyant GA, Kim C, Laqtom NN, Abbasi M, Chan SH, et al. Lysosomal metabolomics reveals V-ATPase and mTOR-dependent regulation of amino acid efflux from lysosomes. Science. 2017;358: 807–813. doi:10.1126/science.aan6298

49. Thwaites DT, Anderson CM. The SLC36 family of proton-coupled amino acid transporters and their potential role in drug transport. Br J Pharmacol. 2011;164: 1802–1816. doi:10.1111/j.1476-5381.2011.01438.x

50. Kinchen JM, Ravichandran KS. Phagosome maturation: going through the acid test. Nat Rev Mol Cell Biol. 2008;9: 781–795. doi:10.1038/nrm2515

51. Greene CJ, Nguyen JA, Cheung SM, Arnold CR, Balce DR, Wang YT, et al. Macrophages disseminate pathogen associated molecular patterns through the direct extracellular release of the soluble content of their phagolysosomes. Nat Commun. 2022;13: 3072. doi:10.1038/s41467-022-30654-4

52. Wu M-Y, Lu J-H. Autophagy and Macrophage Functions: Inflammatory Response and Phagocytosis. Cells. 2019;9: 70. doi:10.3390/cells9010070

53. Mizushima N, Komatsu M. Autophagy: Renovation of Cells and Tissues. Cell. 2011;147: 728–741. doi:10.1016/j.cell.2011.10.026

54. Nakatogawa H. Mechanisms governing autophagosome biogenesis. Nat Rev Mol Cell Biol. 2020;21: 439–458. doi:10.1038/s41580-020-0241-0

55. Bravo-Santano N, Ellis JK, Mateos LM, Calle Y, Keun HC, Behrends V, et al. Intracellular *Staphylococcus aureus* Modulates Host Central Carbon Metabolism To Activate Autophagy. mSphere. 2018;3: 10.1128/msphere.00374-18. doi:10.1128/msphere.00374-18

56. Steele S, Brunton J, Ziehr B, Taft-Benz S, Moorman N, Kawula T. *Francisella tularensis* Harvests Nutrients Derived via ATG5-Independent Autophagy to Support Intracellular Growth. PLoS Pathog. 2013;9: e1003562. doi:10.1371/journal.ppat.1003562

57. Winchell CG, Graham JG, Kurten RC, Voth DE. *Coxiella burnetii* Type IV Secretion-Dependent Recruitment of Macrophage Autophagosomes. Infection and Immunity. 2014;82: 2229–2238. doi:10.1128/iai.01236-13

58. Maedera S, Mizuno T, Ishiguro H, Ito T, Soga T, Kusuhara H. GLUT6 is a lysosomal transporter that is regulated by inflammatory stimuli and modulates glycolysis in macrophages. FEBS Letters. 2019;593: 195–208. doi:10.1002/1873-3468.13298

59. Shen Q, Ray SC, Evans HM, Deepe GS, Rappleye CA. Metabolism of Gluconeogenic Substrates by an Intracellular Fungal Pathogen Circumvents Nutritional Limitations within Macrophages. mBio. 2020;11: e02712–19. doi:10.1128/mBio.02712-19

60. McKinney JD, Höner zu Bentrup K, Muñoz-Elías EJ, Miczak A, Chen B, Chan WT, et al. Persistence of *Mycobacterium tuberculosis* in macrophages and mice requires the glyoxylate shunt enzyme isocitrate lyase. Nature. 2000;406: 735–738. doi:10.1038/35021074

61. Abu Kwaik Y, Bumann D. Host Delivery of Favorite Meals for Intracellular Pathogens. PLoS Pathog. 2015;11: e1004866. doi:10.1371/journal.ppat.1004866

62. Fang X, Shi L, Ding Y, Wang Y, Chen W, Xue J, et al. Salmonella Typhimurium hijacks a host glucose transporter for intravacuolar proliferation. Cell Commun Signal. 2026;24: 438. doi:10.1186/s12964-026-02981-2

63. Gutiérrez S, Fischer J, Ganesan R, Hos NJ, Cildir G, Wolke M, et al. Salmonella Typhimurium impairs glycolysis-mediated acidification of phagosomes to evade macrophage defense. PLoS Pathog. 2021;17: e1009943. doi:10.1371/journal.ppat.1009943

64. van de Ven S, Gardeitchik T, Kouwenberg D, Kluijtmans L, Wevers R, Morava E. Long-term clinical outcome, therapy and mild mitochondrial dysfunction in hyperprolinemia. Journal of Inherited Metabolic Disease. 2014;37: 383–390. doi:10.1007/s10545-013-9660-9

65. Çıkı K, Yıldız Y, Güleray Lafcı N, Lay İ, Anlar B. A Child with Developmental Regression and Electroencephalographic Abnormalities. Clin Chem. 2022;68: 858–860. doi:10.1093/clinchem/hvab284

66. Kaiser JC, Omer S, Sheldon JR, Welch I, Heinrichs DE. Role of BrnQ1 and BrnQ2 in Branched-Chain Amino Acid Transport and Virulence in *Staphylococcus aureus*. Infect Immun. 2015;83: 1019–1029. doi:10.1128/IAI.02542-14

67. Bose JL, Fey PD, Bayles KW. Genetic tools to enhance the study of gene function and regulation in *Staphylococcus aureus*. Appl Environ Microbiol. 2013;79: 2218–2224. doi:10.1128/AEM.00136-13

68. Fauerharmel-Nunes T, Flannagan RS, Goncheva MI, Bayer AS, Fowler VG, Chan LC, et al. MRSA Isolates from Patients with Persistent Bacteremia Generate Nonstable Small Colony Variants In Vitro within Macrophages and Endothelial Cells during Prolonged Vancomycin Exposure. Infection and Immunity. 2023;91: e00423–22. doi:10.1128/iai.00423-22

